# Actin monomer sequestration induces curved neurite outgrowth

**DOI:** 10.64898/2026.12.08.770880

**Authors:** Joseph J. Tidei, Angad Singh, Bradley Somerfield, Eric A. Vitriol, Longhua Zhao, Wanda Strychalski, Patrick W. Oakes, Jordan R. Beach

## Abstract

Directed outgrowth of neurites is essential for the establishment and maintenance of neuronal circuits, requiring intricate cytoskeletal mechanisms that promote persistent extension and directionality. Although it is well established that actin polymerization plays a key role in growth cone protrusion during outgrowth, how actin availability contributes to maintaining directional persistence remains poorly understood. Here, we find that mild sequestration of actin monomers with Latrunculin A (LatA) in cultured primary neurons inhibits the neurite’s ability to maintain straight outgrowth resulting in curved and looping neurites. This phenomenon was dose-dependent, independent of myosin activity, and independent of neurite type as it could be induced in both pre-polarized neurites and maturing axons. LatA-mediated curvature events occurred during active neurite outgrowth with no direction of rotation preference, but maintained a persistent bias in actin accumulation within the growth cone toward the direction of turning. A grow, adhere, bend model applied to an elastic beam demonstrates that the ratio between bending rigidity and off-axis protrusive forces coupled with adhesion is sufficient to recreate the observed phenomenon. Collectively, these data demonstrate that in the absence of physiological levels of actin monomer the internal machinery in the neurite produces biophysical forces that result in persistent curved outgrowth.

## Introduction

Functional neural circuits are developmentally generated by the directed outgrowth of neurites. For some neurites, this journey includes extending over great distances and navigating through challenging environments [1–4]. The inability of neurites to find or follow their appropriate path disrupts neuronal form and function, leading to both cognitive and non-cognitive developmental disorders [5–8]. Guided neurite outgrowth is not restricted to development as peripheral nerve regeneration following damage requires the same basic neurite outgrowth machinery. This highlights the need for coordinated neurite outgrowth across the lifespan of many organisms [9, 10].

The elongation and directionality of neurite outgrowth are governed by two major components: intracellular machinery and extracellular guidance cues. The intracellular machinery is primarily composed of the actin and microtubule cytoskeletons [11–14], while extracellular guidance cues include both soluble and insoluble signaling molecules [15, 16], adhesion molecules [17, 18], and physical properties of the environment (e.g. stiffness) [19, 20]. These extracellular cues direct the intracellular machinery within the neurite to extend, stop, retract, turn, etc. In the absence of extracellular cues, or in a homogeneous environment, the intracellular machinery promotes relatively straight neurite extension [21, 22]. Therefore, by isolating primary neurons and culturing them on uniform substrates in homogeneous media, one can further isolate the properties and mechanics of the intracellular machinery.

Decades of research have established the key features and functions of the intracellular cytoskeletal machinery. Both the actin and microtubule cytoskeletons provide structural support along the shaft of the extending neurite, while microtubules also provide a track for kinesin and dynein motors to transport material to and from the terminal protrusive growth cone [23– 25]. The growth cone is dominated by three actin-based structures: the peripheral domain, the transition zone, and the central domain [23, 26]. The peripheral domain consists largely of filopodia and lamellipodia that drive membrane protrusion at the leading edge through actin polymerization. Sitting just behind the peripheral domain, the transition zone is where the peripheral actin is reorganized into dense actomyosin arcs that restrict entry of microtubules and other material [27]. The central domain at the base of the growth cone acts as an organizational hub with actin filaments and bundled microtubules clustered along with other organelles [28]. Together the coordination of these cytoskeletal architectures in the growth cone regulates the direction of outgrowth.

To investigate the contributions of F-actin during neurite extension, pharmacological agents to block monomer addition onto filaments (e.g. cytochalasin D; CytoD) or sequester actin monomers (e.g. Latrunculin A; LatA) have been widely used [29–38]. While high doses of these drugs block neurite outgrowth entirely, sub-saturating doses enable mildly inhibited neurite outgrowth to continue [36]. Interestingly, decades of studies using sub-saturating doses of CytoD or LatA have included evidence for loss of directional persistence in the form of curving or looping neurites [32–38]. This looping phenomenon, however, often goes unexplored and the few examples of it even being mentioned do not rigorously explore it in detail [29–31], despite the possibility of it providing insight into the mechanisms of how neurites maintain persistent directional outgrowth.

Here, we sought to define how actin monomer sequestration inhibits directional persistence to generate curved and looping neurites. We find that treatment of primary hippocampal neurons with sub-saturating doses of LatA induces neurite looping independent of myosin 2 activity. These loops are generated during active neurite outgrowth and with no preferred direction of rotation. High spatiotemporal imaging of microtubules and actin reveals diminished growth cone formation, increased microtubule penetration through the absent transitional zone to the leading edge, and preferential actin accumulation in the direction of curvature. To establish the physical mechanism underlying these phenotypes, we formulated a geometrically exact, planar elastic filament model that couples tip elongation with Euler–Bernoulli bending and sequential substrate adhesion over a non-adherent active region. By matching simulated trajectories to experimental neurite centerlines, we show that the combined effects of reduced filament flexural rigidity (*EI*) and a sustained normal tip force (*P*) acting across this active region are sufficient to generate and maintain persistent neurite curvature and looping. Collectively, these data indicate that physiological actin levels are required to maintain straight neurite outgrowth while reduced actin availability leads to non-correcting symmetry breaking in the neurite that coupled with adhesion produces curved and looping neurites.

## Results

### Long-term treatment of primary hippocampal neurons with LatA induces neurite curvature in a dose-dependent manner

To define the dependence of early neurite morphology on actin monomer levels, we treated primary rat hippocampal neurons at 2-3 days in vitro (DIV) with DMSO or varying levels of the actin monomer sequestering drug LatA (10 nM, 100 nM or 1000 nM). After 16-20 hrs of treatment, the cells were fixed, immunostained with *β*3-tubulin to define neurite extensions, and large fields of view imaged at low resolution to observe neurite morphology (Fig. 1B). Qualitatively, low dose treatment with 10 nM LatA had minimal impact on overall morphology, while high dose treatment with 1000 nM LatA blunted further outgrowth from the start of treatment, consistent with previous studies [36]. Strikingly, compared to the low and high doses, treatment with the medium dose of 100 nM LatA induced many curved neurites that often formed loops (Fig. 1B).

**Figure 1.**
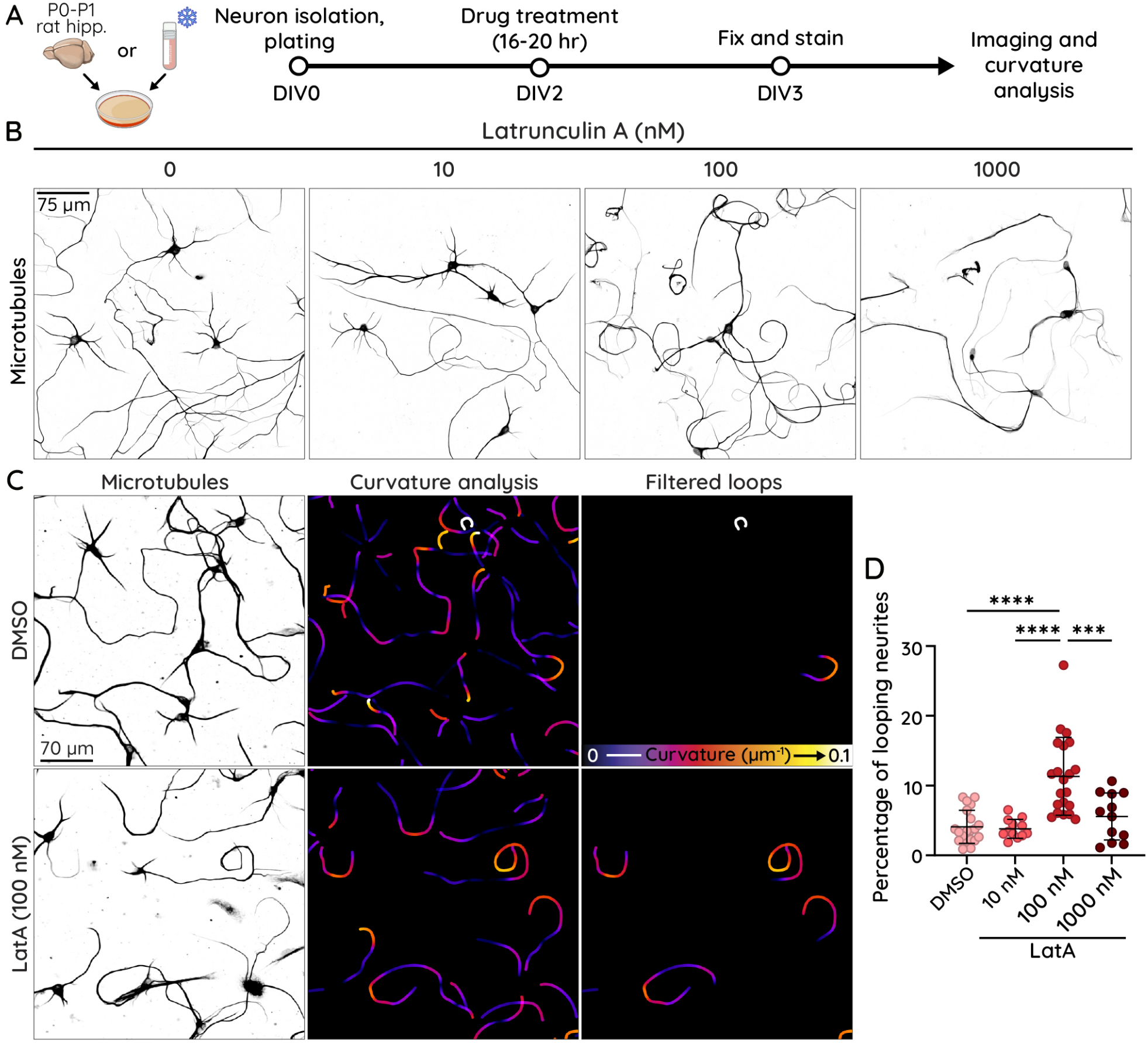
LatA treatment of primary neurons induces neurite looping. **A)** Timeline of drug treatment experiment. In brief, primary hippocampal neurons were isolated from P0-P1 rats or thawed from previously frozen isolations, followed by two days of culturing. Cells were treated with LatA for 16-20 hrs, fixed and immunostained for *β* 3-tubulin and F-actin, then imaged and analyzed for neurite curvature. **B)** Representative images of DIV2 neurons treated with DMSO control, 10 nM LatA, 100 nM LatA, and 1000 nM LatA and immunostained for *β* 3-tubulin. **C)** Example quantification of curvature comparing DMSO and 100 nM LatA treatments. Immunostained images of microtubules in neurites are first traced, then quantified for local curvature, and filtered to identify loops (gradient scales from dark to light with increasing curvature in units *µ*m^−1^). **D)** Percentage of looping neurites out of the total neurites traced. Data was collected from the following n neurite segments in N independent experiments: DMSO, n=1843 and N=7; 10 nM, n=896 and N=4; 100 nM, n=2305 and N=7; 1000 nM, n=677 and N=4. Each dot represents a single field of view. Error bars indicate mean ± SD. One-way ANOVA was used to determine significance with *** = *p* ≤ 0.001 and **** = *p* ≤ 0.0001

To quantify the impact of 100 nM LatA on the F-actin levels that induced this phenomenon, we measured mean F-actin intensity along all neurites and observed a ~50% decrease (Fig. S1), which aligns with previous literature [39]. We then quantified the looping phenomenon by tracing individual neurite segment, calculating the local curvature, and filtering for loops with a radius of curvature less than 375 *µ*m and a total angle change greater than 170°. This filtering isolated both open (<360°) and closed (>360°) looping events while excluding kinked and long curving neurites (Figs. 1C) and ensured that each neurite was only counted once. Significant looping was only found to occur in the 100 nM LatA treatment group compared to 10 nM and 1000 nM LatA groups (Fig. 1D). These data suggest that the lower concentration of LatA creates insufficient actin sequestration to elicit morphological changes, but the higher concentration of LatA results in excessive actin sequestration that severely disrupts the neurite’s ability to extend, leaving a “Goldilocks” concentration that induces this looping phenotype.

### LatA-induced neurite looping is independent of non-muscle myosin 2 activity

Non-muscle myosin 2 (NM2) is a major regulator of actomyosin-based growth cone dynamics and neurite directionality [40, 41]. Therefore, we wanted to test whether NM2 activity was necessary to induce looping by inhibiting myosin activity with blebbistatin. Neurons were treated with DMSO, LatA, blebbistatin, or a combination of LatA and blebbistatin together. Following 16-20 hrs of treatment, neurons were fixed, immunostained, imaged, and the percentage of looping neurites was quantified (Fig. 2A). We found that NM2 inhibition alone was insufficient to recapitulate LatA-induced looping, and NM2 inhibition in the presence of LatA had no impact on LatA-induced looping (Fig. 2B). These data collectively show that looping is an actin phenotype, not an actomyosin-2 phenotype.

**Figure 2.**
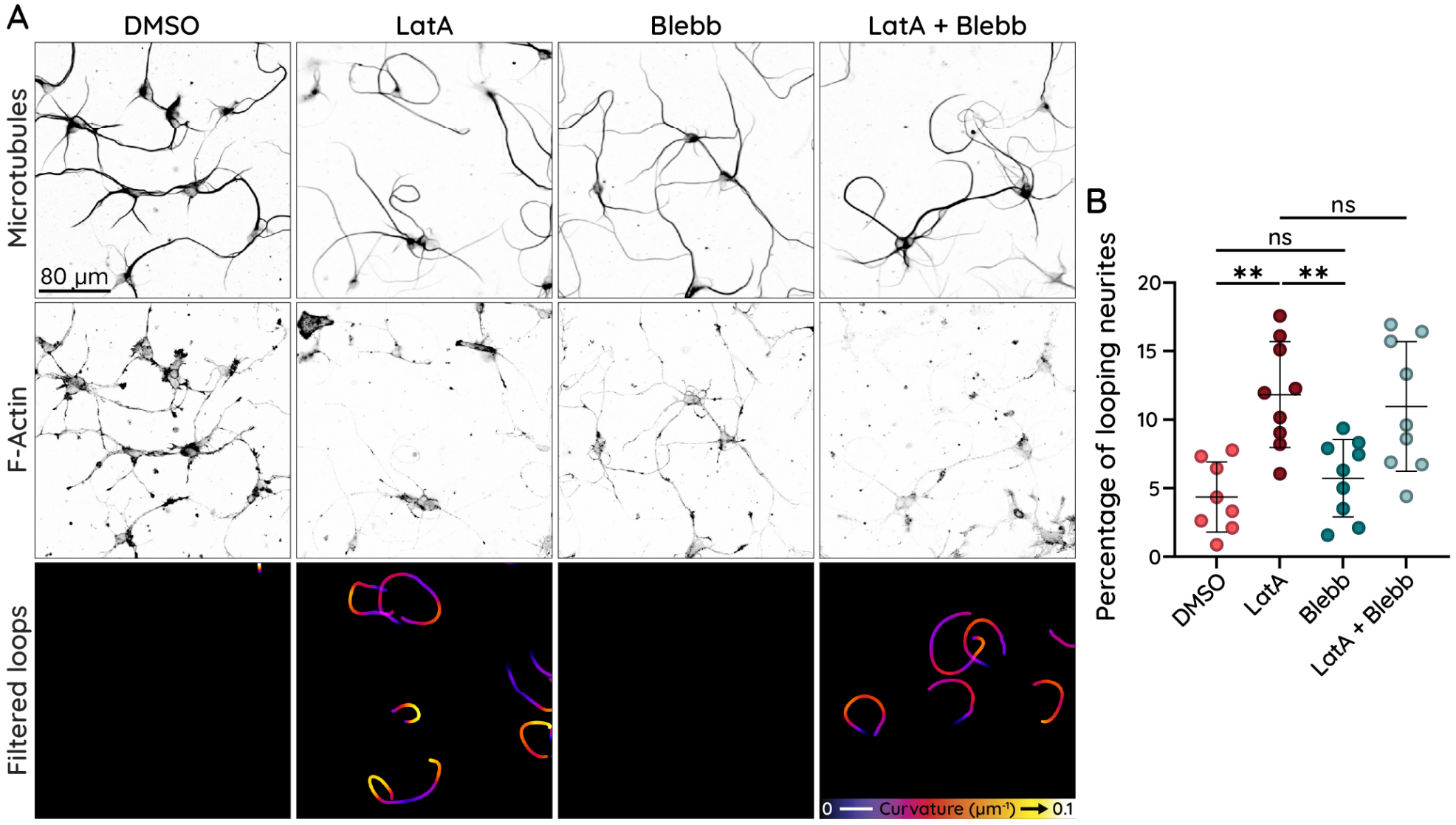
Inhibition of NM2 activity does not alter actin-mediated looping events. **A)** Primary neurons were grown to DIV2 and treated overnight with either DMSO control, 100 nM LatA, 30 *µ*M blebbistatin, or 100 nM LatA + 30 *µ*M blebbistatin, followed by fixation and immunostaining for acetylated tubulin (top row, grayscale) and F-actin (middle row, grayscale). Looping events were filtered out of the total neurite segments traced based on aforementioned criteria (bottom row). **B)** Percentage of looping neurites out of the total neurites traced. Data was collected from the following n neurite segments over 3 independent experiments: DMSO, n=975; LatA, n=1132; blebbistatin, n=1551; and LatA + blebbistatin, n=1258. Each dot represents a single field of view. Error bars indicate mean ± SD. One-way ANOVA was used to determine significance with ns = *p >* 0.05 and ** = *p* ≤ 0.01.

### Looping occurs during active outgrowth and is stochastic in its directionality

To further characterize LatA-induced loop formation, we turned to long term time-lapse imaging. Neurons labeled with F-actin and microtubule probes were imaged before and after addition of LatA. This approach clearly revealed that looping events were exclusively generated during active neurite outgrowth (Fig. 3A; movie M1). Other actomyosin systems are known to be responsible for left-right symmetry breaking [42, 43]. Long-term live imaging of LatA-treated neurons, however, revealed looping events emerging in opposite directions from the same neurite and quantification of a larger population revealed no clear directional preference (Fig. 3B,C; movie M2).

**Figure 3.**
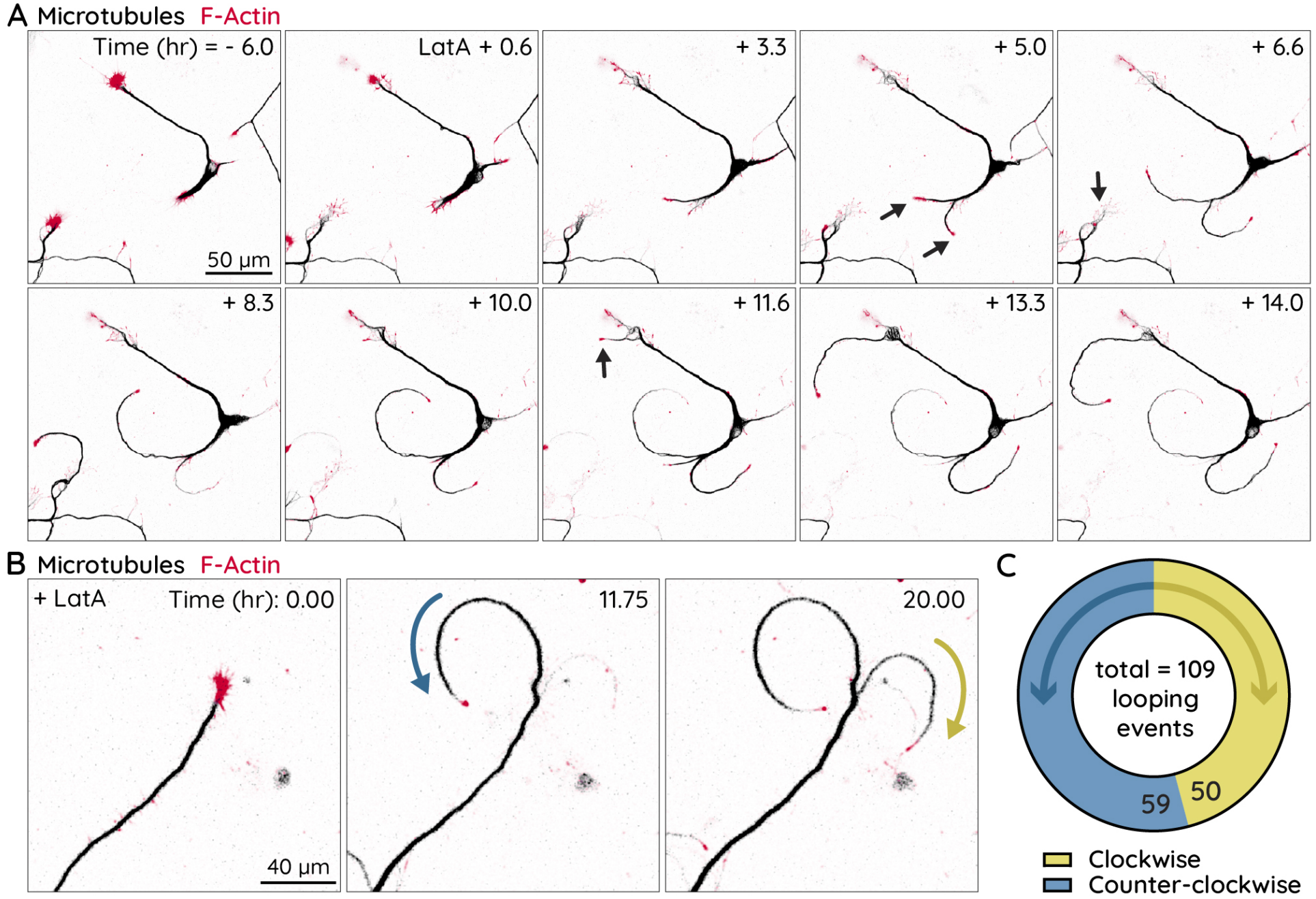
Neurite looping occurs during active outgrowth with no bias in directional rotation. **A)** Time lapse images of DIV2 neurons visualizing microtubules (SPY650-Tubulin, grayscale) and actin (SPY555-FastAct_X, red) (movie M1). First image is 6 hr before treatment, and subsequent frames are time (in hrs) post-treatment with 100 nM LatA. Images were acquired every 20 min. Black arrows indicate the start of looping events. **B)** Time lapse images of a neurite at DIV3 upon treatment with 100 nM LatA in the first frame, followed by two looping events generated off the same neurite in both counter-clockwise and clockwise directions (movie M2). **C)** Donut plot of the rotational directionality based on the manual quantification of 109 total looping events from 5 independent experiments.

### Looping is a general feature of neurites

We next investigated whether neurite looping was a general neurite phenomenon or was a specific feature of dendrites or axons. Isolated hippocampal neurons begin axonal-dendritic specification between DIV1 and DIV2 [44]. Therefore, to analyze pre-specified neurites we cultured cells for one hour, treated with LatA for two hours, and imaged microtubules. Looping events were readily observable within three hours post-plating, suggesting that loop formation can occur prior to axonal-dendritic specification (Fig. 4A). Next, neurons were cultured to DIV6 to allow dendritic-axonal specification to initiate prior to DMSO or LatA treatment. While DMSO-treated neurons displayed the typical shortened dendrites and a longer, relatively straight axon, LatA-treated neurons exhibited loop formation from multiple neurites off the same soma (Fig. 4B). Although this suggests looping is not confined to a single neurite type within an individual neuron, this observation leaves open the possibility that dendrites but not axons are the primary neurite type susceptible to looping.

**Figure 4.**
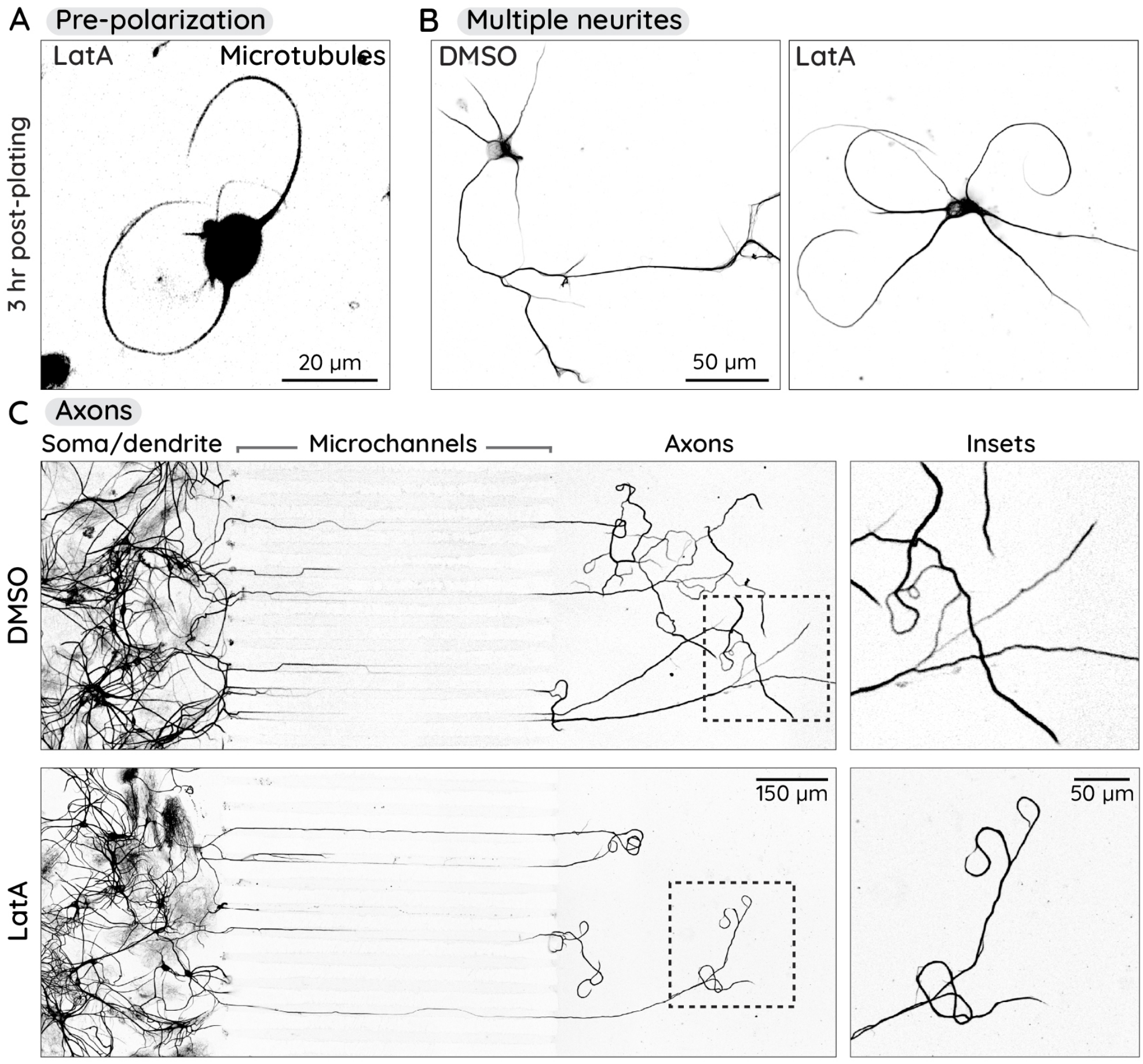
Looping is a general neurite phenomenon. **A)** Primary neurons plated and cultured for 1 hr, then treated with LatA for 2 hr and subsequently imaged microtubules (SPY650-Tubulin). **B)** Primary neurons were cultured for 6 days then treated with either DMSO or 100 nM LatA for 19 hr, followed by fixation and immunostaining for microtubules (anti-acetylated tubulin). **C)** Neurons were plated in the somatodendritic compartment (left side) of a microfluidic device and allowed to grow their axons across the microchannels (middle) into the axonal compartment (right side) for 5 days. Media in all compartments was subsequently treated with either DMSO or LatA for 24 hr. Cells were then fixed and immunostained to visualize microtubules (anti-acetylated tubulin).

To determine whether looping can also occur in more mature axons, cells were plated in one chamber of a microfluidic device and allowed to extend axons through microchannels for five days. Media was then treated in both the somatodendritic and axonal chambers with DMSO or 100 nM LatA for 24 hours. Cells were fixed and immunostained, and tile imaging was performed to capture both the somatodendritic, microchannel, and axonal compartments (Fig. 4C). While a few looping structures could be observed among the more extensive axonal network of the DMSO-treated neurons, similar to earlier quantification (Fig. 1D), the LatA-treated neurons showed multiple looping events scattered across each of the axons entering the distal chamber (Fig. 4C), demonstrating that polarized axons are susceptible to LatA-induced looping. Taken together, these findings show that looping is likely a general behavior of neurites, rather than being restricted to only dendrites or axons.

### Actin accumulation at the growth cone is spatially biased during looping events

Since growth cone turning is normally accompanied by polarized actin assembly towards the direction of turning [45], we next asked whether a spatial bias of F-actin still occurs during LatA-induced turning. We therefore performed high spatiotemporal live-cell imaging of neurites labeled with F-actin and microtubule probes. Consistent with the literature [35, 36, 45, 46], DMSO-treated growth cones were larger and more spread compared to the compact actin bulb of the LatA-treated neurites (Fig. 5A; movies M3 and M4). In DMSO-treated growth cones, a high density of actin in the “transition zone” sterically blocks microtubules from entering the growth cone (Fig. 5B; movie M5). In contrast, LatA-treated growth cones lack this architecture and microtubules often protrude through peripheral zones to the leading edge.

**Figure 5.**
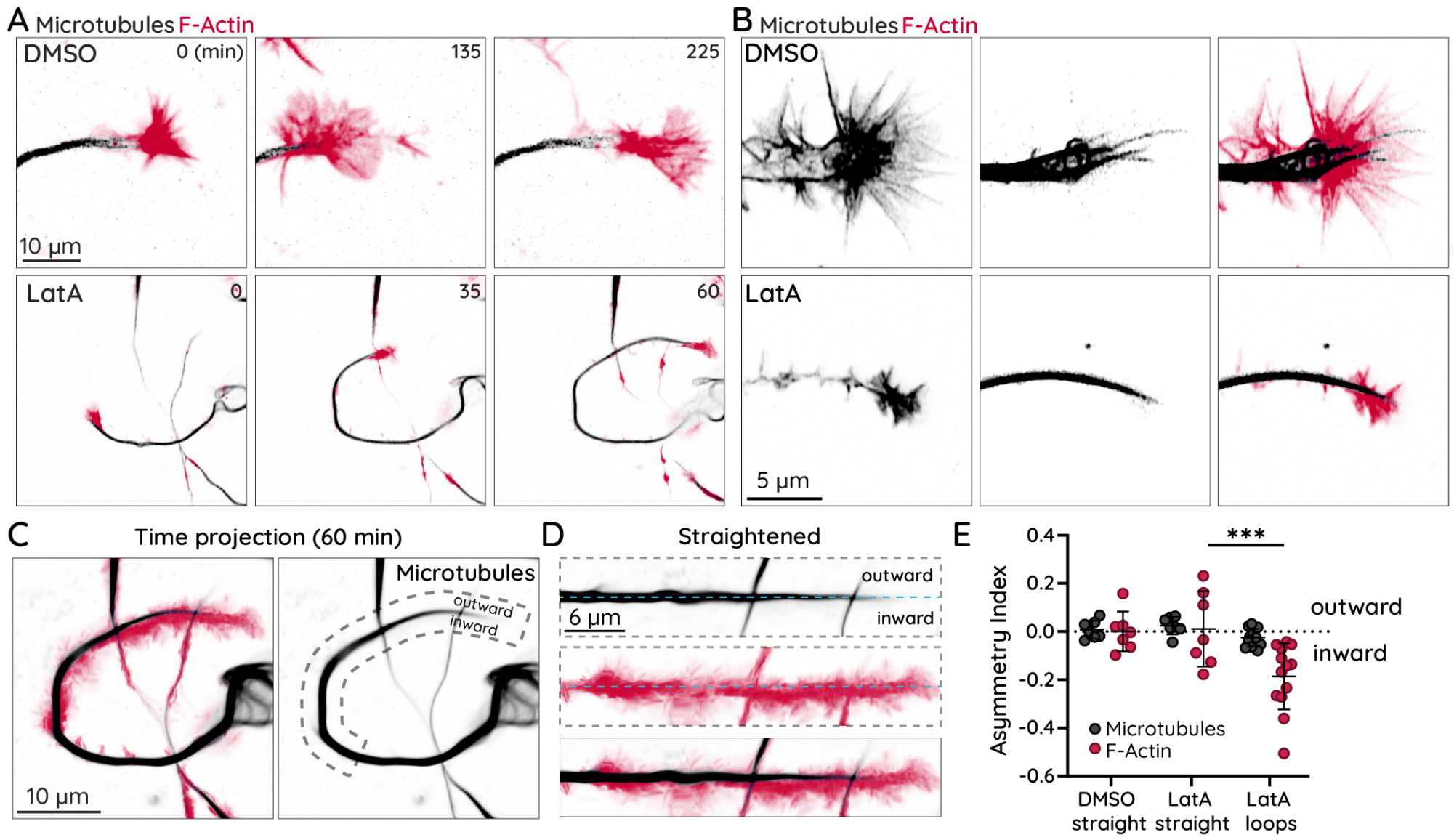
F-actin distribution in growth cones is spatially biased inward towards the curve in LatA-treated neurons. **A)** Select frames from time lapse images of a DMSO-treated neurite (Top row, movie M3) and a LatA-treated neurite undergoing a looping event (Bottom row, movie M4). DMSO-treated neurites were imaged every 15 min over 4 hr and LatA-treated neurites were imaged every 30 sec over the entirety of the loop (1 hr). Actin was visualized using SPY555-FastAct_X and microtubules were visualized using either SiR-Tubulin or SPY650-tubulin. **B)** High resolution images of growth cones from both DMSO (top row) and LatA-treated (bottom row) neurites (movie M5). **C)** Temporal projections of all frames from the 60 min acquisition in (A) showing both the merged images (microtubules in grayscale and F-actin in red), as well as the microtubules alone. The dotted line represents the region to be straightened. **D)** The straightened looping event with the midline of the ROI shown as a blue dotted line separating the outward and inward sides of the neurite with respect to the direction of curvature. **E)** Quantification of the asymmetry index for neurites treated with DMSO with a straight trajectory, LatA-treated neurites with a straight trajectory, and LatA-treated neurites engaged in a looping event. Quantification of the microtubule channel was used as a midline control. Bars indicate mean ± SD (DMSO straight, n=7; LatA straight, n=7; LatA loops, n=13). One-way ANOVA was used to determine significance with *** = *p* ≤ 0.001.

To quantify F-actin’s spatial distribution during both straight and looping events, we generated temporal projections by tracing and straightening the neurite trajectory in maximum intensity projections (Fig. 5C&D). Regions above and below the midline represented areas on the outward and inward sides of the looping event, respectively (Fig. 5C). An asymmetry index was calculated as the difference between the outward and the inward mean fluorescence intensities as a fraction of the total intensity ((outward-inward)/total). The asymmetry index of the straightened microtubule channel was used as a midline control. We found an even distribution of growth cone F-actin on either side of the neurite’s midline in both DMSO- and LatA-treated cells that grew straight, while LatA-treated looping neurites displayed a persistent skewing of F-actin inward towards the direction of the curvature (Fig. 5E). We could not identify sufficient DMSO-treated looping events to quantify, as these are quite rare in the absence of environmental cues. This demonstrates that the accumulation of growth cone F-actin remains spatially biased towards the direction of turning, despite a reduction in actin monomer availability and collapse of the growth cone structure.

### Modeling predicts bending rigidity, normal tip force, and adhesion are key features to recapitulate looping

To better understand the forces that could produce looping, we generated a “Grow-Adhere-Bend” 2D quasi-steady state model of neurite bending (Fig. 6A; see supplementary data). We model the neurite as an inextensible elastic filament with an elastic modulus (*EI*) in the physiological range of bundled microtubules [47–49]. The neurite has an adhered proximal region, representing the neurite shaft, and a distal active region, representing the growth cone. First, a growth phase adds material, Δ*l*, to the distal tip. Then an equivalent length Δ*l* of the proximal-most section of the active region is permanently adhered to the substrate to maintain a constant length, *L*_*a*_, for the active region. Next, a normal tip force (perpendicular to growth), *P***n**_*L*_, representing off-axis actin-based protrusive forces, is applied at the most distal point of the filament, generating internal elastic bending forces and a curved active region. Finally, mechanical relaxation of the filament to a new displaced active centerline position occurs before starting the next Grow-Adhere-Bend iteration.

**Figure 6.**
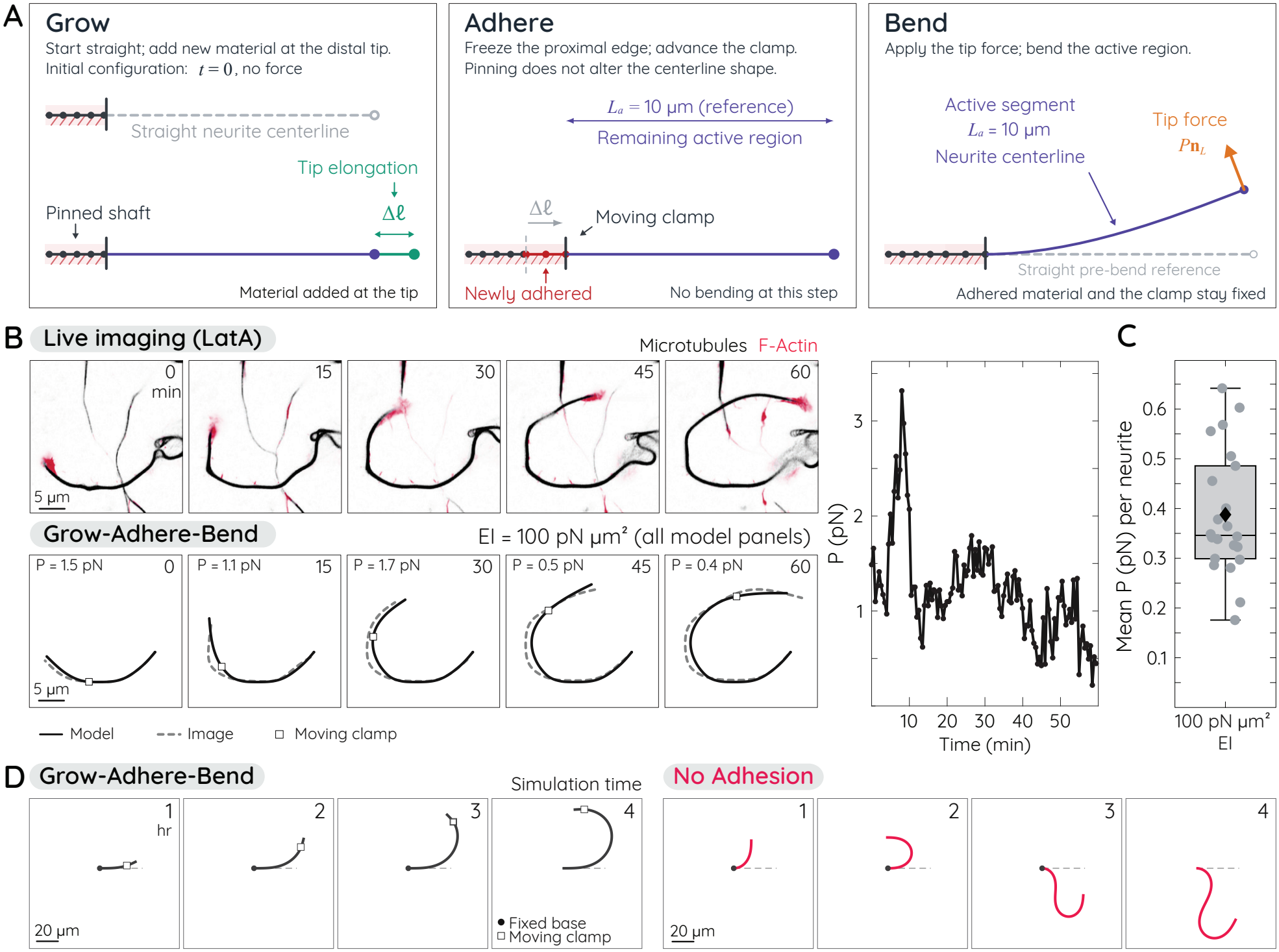
Modeling predicts a physiological normal tip force and shaft adhesion is sufficient to recapitulate looping. **A)** Simplified diagram of sequential steps in the model in which a straight shaft grows, the oldest section of the active region is pinned to the substrate to maintain a constant length, and a normal force is applied to the tip of the active region to initiate bending. **B)** Modeling results (solid black line) mapped onto the live imaging of a LatA treated neuron (dashed line; from Fig.5). The white square marks the position of the adhered filament. The required tip force magnitude to match the trajectory of the neurite is shown in the top corner of each frame and is plotted over time in the graph to the right. **C)** A boxplot showing the mean tip force, P, for *n* = 21 individual neurites. The mean of the set is shown as a black diamond. **D)** Simulation results comparing a grow-adhere-bend model with a model lacking adhesion. The white square in the Grow-Adhere-Bend panels represents the moving clamp where the filament is pinned to the substrate.

Sampling through various parameters for the elastic modulus (*EI*) and normal force (*P*) demonstrates that very stiff neurites are difficult to bend, even with high normal forces, while very flexible neurites bend very easily into small loops (Fig. S2). However, moderate elastic moduli with intermediate normal forces generate larger loops that resemble LatA-induced neurite looping, highlighting that the ratio between the elastic modulus and the normal force is the critical determinant in enabling loop formation. Notably, the modeled elastic moduli and normal forces are within expected physiological values for microtubule bundle stiffness and transmitted protrusive forces [47–50].

We next asked if this model could accurately recapitulate an individual live neurite looping event. We identified the neurite centerline at every time-point (Fig. 6B; movie M6), determined the curvature of that centerline, and calculated a normal tip force that could produce that curvature with a constant moderate bending rigidity (*EI* = 100*pN* · *µm*^2^). The dynamic Grow-Adhere-Bend model (solid line) nearly overlaps perfectly with the image centerline (dashed line) from a single looping event. The derived normal tip forces fluctuate throughout looping, consistent with dynamic actin protrusive forces, but remain within physiological value ranges (on the order of ~ 0.3 to 3 pN [50]; (Fig. 6B)). To test this approach over a large number of looping events, we used fixed images where more loops could be identified and fit our model to the centerline of individual loops. With a constant elastic modulus, we found that an average normal force of about 0.4 pN could reproduce the distribution of looping events (Fig. 6C).

Finally, we tested the relevance of adhesion in the model. We used a constant moderate elastic modulus (*EI* = 100*pN* · *µm*^2^) and a dynamically calculated normal tip force to fit a static centerline (as in Fig. 6C) and accurately recreate a looping event with adhesion (Fig. 6D; left panels; movie M7). Using the same elastic modulus and normal tip force at every iteration of the model in the absence of adhesion, however, results in non-physiological buckling and displacement of the neurite (Figs. 6D; right panels). We next asked if reducing the normal tip force could potentially minimize this buckling and displacement caused by internal elastic bending forces. We used a model with constant elastic modulus and constant normal tip force of *P* = 0.1*pN*, which recreated the buckling and displacement when adhesion was removed (Fig. S3). Reducing the normal tip force to *P* = 0.01 and 0.001 pN in the non-adherent model does limit buckling but fails to produce the looping architecture (Fig. S3). These results suggest that adhesion is a critical element of neurite curving that helps resist internal elastic bending forces.

Collectively then, LatA-induced neurite looping, and presumably neurite turning, could essentially be replicated with shaft adhesion, off-axis growth cone protrusive forces, and decreased bending rigidity.

## Discussion

Unperturbed neurites in uniform media on a uniform substrate grow relatively straight (i.e. persistent unidirectional outgrowth). While stochastic variations can alter this trajectory slightly, the default program is a straight path that moves the growth cone as far away from the soma as possible. Examples of looping neurites in response to actin inhibition, however, abound in many published works [32–38], and yet are rarely mentioned or explored in depth [29–31]. Here, we found that long term inhibition of actin polymerization in cultured primary hippocampal neurons induced a dose-dependent increase in neurite curvature (Fig. 1) that was independent of myosin 2 activity (Fig. 2). Looping could be induced in both pre-polarized neurites and maturing axons, suggesting this phenotype is likely a fundamental property of all neurites and an inherent property of the internal outgrowth machinery (Fig. 4). Looping occurs during neurite outgrowth with no initial preference in direction (Fig. 3), but with a consistent bias in actin accumulation at the growth cone in the direction of turning (Fig. 5). Here, we speculate on the mechanism(s) and implications of our observations.

Curiously, when the actin cytoskeleton is perturbed, outgrowth does not become erratic or wandering, but instead becomes persistently off-axis, resulting in curved trajectories. Therefore, neurite looping is not a loss of persistence, but rather a loss of straightness. Early studies speculated that a defining contribution to straight neurite outgrowth is the high bending rigidity of the microtubules in the neurite shaft [51, 52]. It is likely that stochastic off-axis growth cone protrusive forces are insufficient to overcome this rigidity, especially since the microtubules are largely bundled [53–55]. The microtubule bundles in the neurite shaft are further supported and reinforced by a cortical actin network [54]. When cortical actin is depleted, shaft bending rigidity is potentially decreased due to loss of actin constraint, reduced microtubule bundling, and/or increased microtubule flexibility via acetylation [37]. Any of these could provide more degrees of freedom for microtubule directionality, increasing the likelihood of off-axis growth and enabling neurite curving.

However, none of these mechanisms explain why neurites persist in their curved trajectories once the initial symmetry breaking occurs. Therefore, other growth cone-based mechanisms must be contributing to LatA-induced neurite curvature. Dense actomyosin networks in the transition zone are known to create a steric barrier between the shaft and the peripheral growth cone [27]. When actin is inhibited, microtubule growth and motor-mediated microtubule sliding enables microtubule penetration through the transition zone and into the leading edge without the cortical constraints experienced in the neurite shaft (Fig. 5) [56]. We suggest two potential biophysical impacts of this microtubule extension. First, dynamic instability and uneven microtubule growth produces more individual microtubules or smaller bundles in the periphery that can be bent with less off-axis protrusive force than the stiff bundles in the shaft. Second, microtubules that reach the leading edge will meet resistance from membrane tension, causing a buckling event. Any or all of these will create curved microtubules and curved neurites. Once curved, bending these microtubules back in the opposite direction becomes energetically unfavorable. Collectively then, an essential part of our model is that decreasing microtubule bending rigidity is a key to enabling neurite curving and loop formation.

It is striking that loops are only seen with mild actin sequestration and not myosin inhibition (Fig. 2). Both treatments alter the growth cone actin cytoskeletal geometry, allowing microtubules to penetrate into the peripheral zone. Myosin inhibition, however, leads to unrestrained polymerization at the leading edge and proliferation of nascent adhesions in every direction [57]. Actin monomer sequestration, conversely, destabilizes adhesion formation by reducing actin retrograde flow that is necessary to engage the molecular clutch [58]. As our data clearly shows that looping is formed during outgrowth, adhesion must be required to maintain the curved trajectory. We speculate that biased actin in the smaller growth cone preferentially promotes adhesion formation in the direction of looping (Fig. 5), while reduced actin on the opposing side of the growth cone limits adhesion formation. Such a mechanism would reinforce persistent protrusion following the initial symmetry breaking event.

Mathematical models provide a flexible framework to test competing mechanisms of neurite growth, having evolved from early tension-elongation compartment formulations [59–61] to detailed 3D mechanistic representations of cytoskeletal coordination [62]. Existing literature spans several primary directions, including continuum and partial differential equation frameworks [63], stochastic growth models [64, 65], mechanochemical models of axonal elongation [66–69], axon guidance models [70–72], and computational system-level models [73–76]. Most recently, Kassianides, Goriely, and Oliveri [77] introduced a multiscale mechanics framework for axonal mechanotaxis that integrates morphoelasticity, distributed substrate adhesion, active mechanics, and intracellular transport. While these multiscale and 3D models capture rich subcellular detail, our reduced-order, geometrically exact 1D planar filament model bridges the gap between analytical tractability and large-rotation neurite morphology on 2D substrates. By coupling tip elongation with Euler–Bernoulli bending and sequential substrate pinning over a fixed active length *L*_*a*_, our framework isolates the macroscopic mechanical interplay between flexural rigidity (*EI*), active unpinned length, and localized growth-cone loads (*P*). This simplified formulation enables direct inverse inference of effective tip forces from experimental microscopy images and demonstrates how adhesion destabilization and asymmetric protrusive forces drive persistent neurite looping. Furthermore, while the present formulation is deterministic, stochastic fluctuations in growth-cone signaling and cytoskeletal dynamics can be readily incorporated into future extensions via time-varying or random distributions of effective *P*.

It is important to consider our pharmacological actin sequestration data in the context of previous studies exploring actin regulation in growth cone dynamics. It was previously demonstrated that actin monomer availability is not simply permissive for growth cone motility, but is spatially and temporally regulated during membrane protrusion and axon guidance. Monomeric “G-actin” becomes enriched at the leading edge of growth cones and asymmetrically distributed during attractive turning, with profilin and thymosin *β*4 contributing [78]. Notably, depletion of thymosin *β*4 enhances axonal outgrowth but abolishes attractive turning toward BMP7, demonstrating that perturbations in actin monomer regulation can uncouple neurite elongation from directional control. Furthermore, functionally distinct pools of actin monomers support different aspects of protrusive actin dynamics [79]. Our findings reveal a complementary phenotype in which mild pharmacological sequestration of actin monomers permits continued neurite extension but promotes persistent turning in the absence of directional extracellular cues. One possibility is that different actin assembly pathways exhibit differential sensitivities to monomer limitation, or that competition for a limited pool of polymerization-competent actin [80] favors the maintenance of an established protrusive network at the expense of competing protrusions. Such mechanisms could contribute to the persistent asymmetric F-actin accumulation observed here and may be regulated physiologically by actin monomer-binding proteins and mechanisms of filament turnover and monomer recycling. This raises the intriguing possibility that transient restriction of actin monomer availability could amplify or prolong a growth cone turning response, even after the initiating guidance cue is removed. Conversely, restoration of monomer availability might facilitate the redistribution of protrusive activity and the resumption of straight outgrowth. Future studies examining the spatial regulation of actin monomer availability and its endogenous regulators during growth cone turning will be important for testing these possibilities.

Collectively, this work reinforces that straight neurite outgrowth in uniform environments is a complex biophysical process that requires physiological levels of actin to proceed. Mild global actin sequestration tips a balanced symmetric outgrowth system into self-reinforcing asymmetric system. Therefore, neurite outgrowth must encompass careful and constant tuning of the biophysical forces to efficiently extend. Future studies that complement our investigation of this complex internal machinery with environmental chemoattractants, chemorepellents, and substrates should yield additional insight and amplified complexity.

## Methods

### Primary rat hippocampal neuron isolation and culture

Primary rat hippocampal neurons were dissected from the brains of P0-P1 rats. Hippocampi were isolated and pooled from male and female rats, followed by 3 washes in dissection buffer (HBSS without Ca^2+^ and Mg^2+^, HEPES 10 mM pH 7.3). Tissue was dissociated in trypsin solution (0.25% trypsin-EDTA, 0.5 mg/mL DNase, 10 mM HEPES pH 7.3) at 37°C for 18 min. After washing tissue three times in plating media (Neurobasal-A media, 10% FBS, 1% GlutaMAX, 2% B-27 supplement, 1% Pen/Strep), cells were mechanically dissociated 15-20 times using a P1000 pipette tip cut to a bore of roughly 2 mm. Neurons were counted and either diluted down in plating media to a density of 25,000 cells per cm^2^ to be plated onto 100 *µ*g/mL Poly-D-Lysine and 10 *µ*g/mL laminin-coated coverslips, or frozen down in cryosolution at a density of 1.25 x 10^6^ cells/1 mL (CryoStor CS10, STEMCELL Technologies) to be thawed for plating later. Neurons were incubated in a 37°C chamber at 5% CO_2_. After one hr post-seeding, cells were given a full media change in warm growth media with glial inhibitor (Neurobasal-A media, 1% GlutaMAX, 2% B-27, 1% Pen/Strep, 2 *µ*M Cytosine Arabinoside). Neurons were left undisturbed in the incubation chamber until experiments were performed.

For thawing neurons, cryovials were quickly warmed in a 37°C water bath until a small ice crystal was left. Cells were transferred to a 15 mL conical tube and slowly diluted with 9 mL of warm plating media. Cells were spun down for 5 min at 400g, followed by aspiration of the supernatant. The cell pellet was flicked to resuspend cells, then warm plating media was added up to roughly 1 mL total volume. Neurons were mechanically resuspended using a cut P1000 tip, then counted, diluted down to the previously mentioned density, and plated onto coverslips.

### Drug treatments

For curvature analysis experiments, neurons were plated and allowed to culture for two days. On day two, half of the growth media from the well was pulled and 2x concentration of the final target was added to it for the following drugs: Latrunculin A (10 nM, 100 nM, and 1000 nM, Enzo BML-T119-0100) and (-)-blebbistatin (30 *µ*M, Cayman Chemical 13013). Equal volumes of DMSO were used as control. For remaining experiments, Latrunculin A was added in a similar fashion at 100 nM for least 1 hr before imaging.

### Cell fixation and immunostaining

Neurons were quickly washed in warm PBS (without Ca^2+^ and Mg^2+^), followed by 20 min room temperature fixation with 4% paraformaldehyde, 0.175% glutaraldehyde, and 0.2% Triton X-100 in cytoskeletal buffer (CB) (0.1 M MES, 0.03 M MgCl_2_, 1.38 M KCl, 0.02 M EGTA in 1 L H_2_O). Fixation buffer was removed and blocking buffer (CB, 7% Normal Goat Serum) was added for 15 min at room temperature. Blocking buffer was removed and cells were incubated overnight at 4°C with primary antibodies diluted in antibody solution (CB, 0.5% Triton X-100, 5% Normal Goat Serum). The next day, cells were washed 3x with PBS + 0.05% Tween 20 for 15 min each on a rocker, then incubated with secondary antibodies diluted in antibody solution for 1 hr at room temperature. Cells were again washed 3x with PBS + 0.05% Tween 20, then either mounted with ProLong Glass antifade mountant (ThermoFisher, P36980) for coverslips or topped off with PBS in 4-well chamber slides (Cellvis, C4-1.5H-N).

### Antibodies and live cell probes

The following primary and secondary antibodies were used for immunostaining of fixed neurons: Anti-*β*3 Tubulin (Cell Signaling Technologies, 45058S, 1:300). Anti-Acetylated Tubulin (Sigma-Aldrich, T7451, 1:2000). Phalloidin-Atto 647N (65906, Sigma-Aldrich, 1:300). Phalloidin AlexaFluor 488 (Thermo Fisher, A12379, 1:300) Goat Anti-Mouse AlexaFluor 488 (Thermo Fisher, A32723, 1:500). Goat Anti-Rabbit AlexaFluor Plus 647 (Thermo Fisher, A32733, 1:500)

To visualize cytoskeletal dynamics in living neurons, F-actin was labeled with the jasplakinolide-derived probes SPY555-FastAct_X (Cytoskeleton Inc., CY-SC209, 1:1000) or SPY555-Actin (Cytoskeleton Inc., CY-SC202, 1:1000). Microtubules were labeled using the docetaxel-derived probes SPY650-Tubulin (Cytoskeleton Inc., CY-SC503, 1:1000) or SiR-Tubulin (Cytoskeleton Inc., CY-SC002, 1:1000). SPY probes were added one hr prior to imaging and left in solution throughout the imaging process, while SiR-Tubulin was added one prior to imaging, then carefully washed out with warm growth media before being put on the microscope.

### Microfluidic device

Microfluidic devices were purchased from eNUVIO Inc. (eN-o4-001). Substrate coating, plating, and immunostaining protocols were followed according to the product manual. Devices were coated in all three compartments with 100 *µ*g/mL Poly-D-Lysine, followed by 10 *µ*g/mL laminin. Neurons were seeded in one chamber at a density of 170,000 cells / cm^2^, cultured for five days, then treated overnight with either DMSO or 100 nM LatA in both chambers. Cells were then fixed and immunostained following the previously mentioned protocol.

### Microscopy

All imaging was performed on a Zeiss LSM880 Airyscan (unless otherwise stated) and raw images were processed in Zen software before continuing with analysis: Figures 1, S1 and 2 were acquired with an LCI Plan-Neofluar 25x/0.8 water immersion objective in Airyscan Fast mode at 1.2x zoom. Images were acquired using 488 nm and 633 nm excitation lasers with a pixel size of 74.4 nm. Large field-of-view images were collected as 3×3 tile scans and stitched together. Figure 3A was acquired with a Plan-Apochromat 40x/0.95 air objective in Airyscan Fast mode at 1.0x zoom. Images were acquired using a 561 nm and 633 nm laser with a pixel size of 87.7 nm, and time-lapse imaging was captured every 20 min over 60 hrs. Figure 3B-3C and 4A were acquired with either a Plan-Apochromat 40x/0.95 air objective, Plan-Apochromat 63x/1.4 oil objective, or a Plan-Apochromat 20x/0.8 air objective. Time-lapse images were acquired using Airyscan SR with R-S detector mode, and at a time interval ranging from 30 sec to 20 min in order to capture multiple frames of the looping events. Figure 4B was acquired with a Plan-Apochromat 20x/0.8 air objective in Airyscan Fast mode at 1.0x zoom. Images were acquired using a 633 nm excitation laser with a pixel size of 72.2 nm. Figure 4C was acquired using a Plan-Apochromat 20x/0.8 air objective in Airyscan Fast mode at 1.0x zoom. Images were acquired using 488 nm and 633 nm excitation lasers with a pixel size of 106.1 nm. Large field-of-view images were collected as 4×4 tile scans and stitched together. Figure 5A (top row) was acquired using a Zeiss Axio Observer 7 with Apatome 3 and a Plan-Apochromat 20x/0.8 M27 air objective using 1.8x zoom. Images were acquired every 15 min using 561 nm and 633 nm excitation lasers and a pixel size of 100.75 nm. Figure 5A (bottom row) and 5B were acquired using a Plan-Apochromat 63x/1.4 oil objective in Airyscan SR mode at 3.0x zoom and imaged at intervals of 30 sec and 10 sec, respectively. All live imaging was performed in environmental incubation chambers at 37°C and 5% CO_2_ while using Zeiss Definite Focus.

### Quantification of looping events

Manual tracing of neurites was performed in Affinity Designer 2 and traces were converted to skeletons in FIJI. Skeletons were analyzed in Python to identify the start- and end-point of each trace and to determine the XY coordinates of all points along the trace. Paths with fewer than 200 data points (approximately 30 *µ*m in length) were excluded from further analysis. For each point “A” along the path, a second point “B” 100 points (15 *µ*m) before and a third point “C” 100 points further along the path were used to calculate the circumcenter of the three points ABC. The distance between the central point and the circumcenter was used to find the radius of this circumcircle, and the curvature was calculated as the multiplicative inverse of this radius. The cross product of the vectors BA and AC was also calculated to differentiate between clockwise and counter-clockwise curvature. These curvature values were then smoothed out using a rolling average of 250 data points (18.6 *µ*m) centered on the point. The smoothed curvature values of each neurite trace were then inspected and filtered for loops that met our criteria. Areas of curvature less than 0.0026 *µ*m-1, equivalent to a radius greater than 375 *µ*m, were excluded to identify the start- and end-points of each potential loop. This breaks each neurite into a series of high curvature regions. Regions fitting this criteria were then measured for their angle change, with traces having an angle change less than 170° being eliminated. Finally, in neurites with multiple sections of curvature fitting these criteria, only the section with the highest angle change was counted, thereby only counting a looping neurite once, regardless of the number of looping regions. The total number of regions that remained were identified as loops and counted as a percentage of the total neurites analyzed.

### Quantification of spatial actin bias

Time lapse images of DMSO- or LatA-treated neurites were acquired by imaging at intervals of 30 sec to 20 min and collecting both microtubule and actin channels. Temporal max projections were created in FIJI, followed by drawing a segmented line down the midline of the microtubule channel (from the proximal to the distal end of the neurite). The line was dilated to capture the width of the growth cone actin, then straightened. Artifacts from other neurites or debris were removed, and rectangular ROIs were generated to capture the top and bottom half of the straightened images. Mean fluorescence intensity was collected from each half of both channels, and an asymmetry index was calculated (outward - inward / total). The microtubule channel was used as a control to confirm the segmentation was equal, and the direction looping was kept consistent to ensure the upper half of the images always correlated to the outward side of the loop and the bottom half correlated to the inward side of the loop.

### Neurite Modeling

A full neurite model description is included in the Supplemental Material.

## Acknowledgments

We thank Dr. Paul Jenkins and Lab for guidance and training on rat hippocampal neuronal isolations and culturing. Brain, cryovial, and culture dish cartoons in Fig. 1 were pulled from the NIAID NIH BIOART repository (369, 87, and 404, respectively). This work was supported in part by National Institutes of Health grants R35-GM138183 to J.R.B, R01-GM148644 to P.W.O., R35-GM137959-06S2 to E.A.V.

## Author Contributions

JJT, JRB, and PWO conceived the project. JJT and BS performed experiments. JJT, BS, and AS analyzed data. AS, LZ, and WS generated the model. All authors wrote, edited, and approved the manuscript.

## Conflicts of Interest

The authors declare no conflicts of interest.

## Supplemental Information

## Neurite model description

We model the neurite as an inextensible elastic filament (rod). Although the filament is a 3D cylindrical structure, its radius is very small compared to its length. The filament also adheres to the 2D substrate, so motion in the *z*-direction can be treated as negligible. Therefore, we define the neurite as a parametric 1D curve in a 2D space, represented mathematically as ***r***(*s, t*) = (*x*(*s, t*), *y*(*s, t*)), where *s* denotes the spatial parameter (position along the rod), and *t* represents time.

The filament experiences internal elastic bending forces as well as forces at the right-most tip due to polymerization (i.e. growth). The actin network is assumed to exert a loaded bending moment and shear-force at one tip (*s* = *L*), while the other tip is clamped (fixed in space). Inextensibility is enforced throughout the rod. A schematic of the filament is shown in Fig. S4. The model is separated into a growth stage followed by mechanical equilibration. We assume that viscous drag forces acting on the filament are small compared to the forces described in our model and are therefore negligible. The filament is assumed to grow at a constant velocity *v*_*g*_ in the tangential direction to the tip at *s* = *L*.

To track tip growth, we include a variable *G* that represents the amount of neurite accumulating at the tip. At each time step of the simulation *t*^*n*^ = *n* Δ*t, G* is updated according to

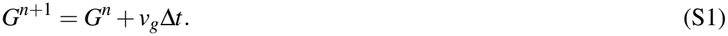

If *G*^*n*+1^ ≥ Δ*s*, where Δ*s* represents the spacing along the filament, a new point is added to the filament and the amount Δ*s* is subtracted from *G*. The clamped point at time *t*^*n*^ (located at *s* = 0, ***r***(0) = (*x*_0_, *y*_0_)) is assumed to adhere to the substrate and is fixed in space. The point adjacent and to the right of (*x*_0_, *y*_0_) is then treated as the new clamped point for the next time step. We assume the active length of the filament is fixed at *L*_*a*_.

Next, we describe the mechanical model of the neurite. We specify the strain energy of the filament, then use the principle of virtual work to derive internal force balances in the rod and at its boundary. We begin by describing the model variables. First, the coordinates of the curve are given by ***r***(*s*) = (*x*(*s*), *y*(*s*)) along a reference material coordinate *s. θ* (*s*) represents the angle of the unit tangent vector relative to the spatial coordinates. The local axial deformation is given by *g*(*s*) = ∥***r***_*s*_(*s*)∥. The internal force resultant transmitted across a cross-section of the rod is ***Q***(*s*). The internal scalar bending moment field along the rod is *m*(*s*). The classical Euler-Bernoulli linear constitutive relation between bending moment and curvature is given by

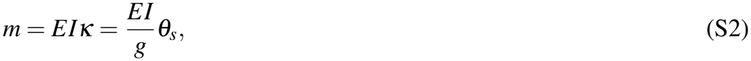

where *EI* is the flexural rigidity and *κ*(*s*) is the curvature of the elastic rod (neurite). To connect the variables ***r***, *θ*, and *g* in the model, we apply the constraint

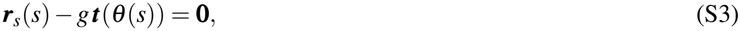

where ***t***(*θ*) denotes the unit tangent vector ***t***(*θ*) = (cos(*θ*), sin(*θ*)). Note that *θ* = *θ* (*s*). Physically, this constraint can be interpreted as linking the filament’s position to its geometry by specifying that the unit tangent vector along ***r***(*s*) is ***t***(*s*) = ***r***_*s*_(*s*)*/*∥***r***_*s*_(*s*)∥. The filament’s internal elastic energy along with the kinematic constraint Eq. S3 is given by

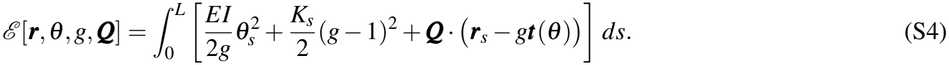

The first and second terms in the integral represent the bending and stretching energies, respectively, while third term enforces the kinematic constraint. *EI* represents the bending rigidity, and *K*_*s*_ is a constant representing the filament stiffness. The model equations are derived from applying the principle of virtual work. Perturbations are applied to each of the variables ***Q***(*s*), ***r***(*s*), *g*(*s*), and *θ* (*s*), resulting in the variation *δ ℰ* = 0, where

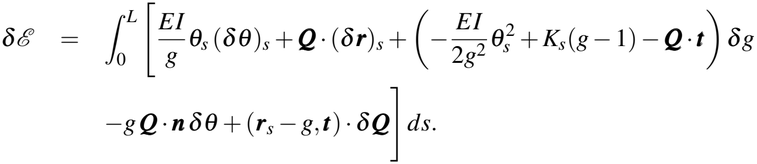

After setting *δ ℰ* = 0 for each of these small variations, we arrive at the additional model equations

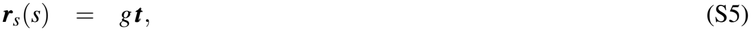

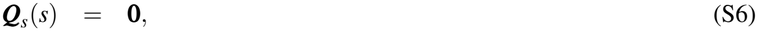

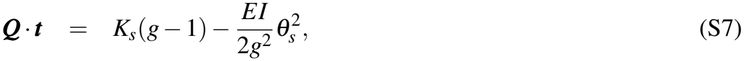

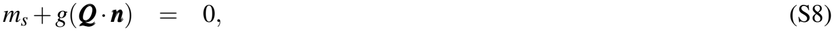

with boundary conditions

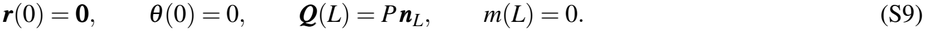

Eq. S5 is a result of local variation with respect to the internal force *δ* ***Q***, and is the imposed constraint. The internal force balance in the rod is given by Eq. S6, and is derived by considering the variation of the centerline *δ* ***r***_*s*_. Eq. S7 is derived from considering variation with respect to local stretch *δg*, and Eq. S8 arises from variation with respect to the tangent angle *δθ*_*s*_.

The boundary condition ***Q***(*L*) = *P****n***_*L*_ represents the internal force vector resultant evaluated at the tip (*s* = *L*) that balances the applied external load *P*. Our model only allows for a very small amount of stretching or compression in the tangential direction due to a large value of *K*_*s*_. Therefore, the boundary conditions are applied perpendicular to the neurite and in the normal direction.

The boundary condition *m*(*L*) = *M* represents an applied endpoint bending moment. Note that the bending moment in our model is given by

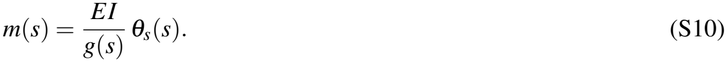

In a 2D planar model constrained to the *xy*-plane, the scalar bending moment *m*(*s*) acts about the out-of-plane *z*-axis. It induces in-plane flexural curvature, given by *κ* = *θ*_*s*_*/g* in our model, by rotating the local tangent vector. In the next subsection, we derive additional formulas for curvature expressed in terms of applied forces at the tip.

Readers familiar with classic linear Euler-Bernoulli beam theory often recognize the fourth-order relation ***r***_*ssss*_ = ***f*** (or *EIw*^′′′′^ = *q*, where *w* is displacement in 1D), which assumes small slopes (*w*^′^ ≪ 1) and maps deflections to a fixed spatial axis *x*. Our model is the geometrically exact, intrinsic counterpart to this classical equation. Because growing neurites undergo large rotations and reorientations in 2D space, the small-slope approximation breaks down. To retain exact geometry without linearization, we parameterize the centerline using the parameter *s* and local orientation angle *θ* (*s*). Under this formulation, the standard two differentiations of bending stiffness 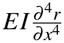 are split into two first-order equilibrium equations. The equation that relates curvature to moment *m*(*s*) = *EIκ*(*s*), where *κ* = *θ*_*s*_*/g* replaces *w*^′′^. The equation that relates moment to force balance is *m*_*s*_ + *g*(***Q*** · ***n***) = 0, where the derivative of the bending moment generates the internal transverse shear force ***Q*** · ***n***, replacing −*EIw*^′′′^. Differentiating once more via ***Q***_*s*_ = **0** recovers the overall force balance, forming a set of equations that reduce precisely to ***r***_*ssss*_ = **0** in the limit of small angles *θ* ≪ 1 and unit stretch *g* ≈ 1.

### Curvature

Neurite curvature is an important output from our model. From Eq. S5 in our model, ***r***_*s*_(*s*) = *g* ***t***(*θ* (*s*)), and curvature *κ* is given by,

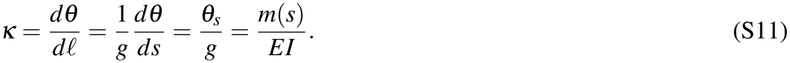

where *l* represents the filament’s arc length and the last equation is from the Euler–Bernoulli/Kirchhoff constitutive law for bending. Integrating Eq. S6 with respect to *s*, and applying the boundary condition ***Q***(*L*) = *P****n***_*L*_, we obtain ***Q***(*s*) = *P****n***_*L*_. Taking the normal component of ***Q***(*s*) and simplifying yields

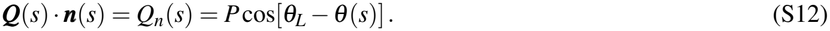

Next, we integrate the moment balance Eq. S8 and apply the boundary condition *m*(*L*) = 0 to obtain

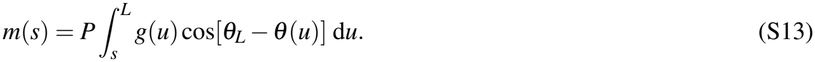

From Eq. S11, we have that

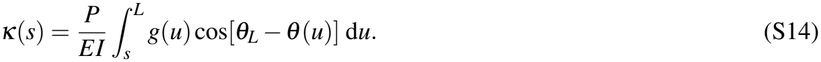

Note that while an applied force *P* causes the tip to rotate in space by bending the upstream neurite shaft, it exerts zero internal moment at its point of application, *m*(*L*) = 0. Next, we simplify Eq. S14. We recall that the arc length of the rod is given by

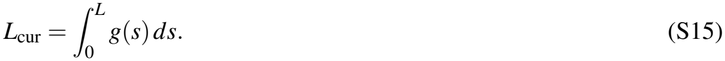

For an inextensible rod, *g*(*s*) ≈ 1 and we set *L*_cur_ = *L*. We then define

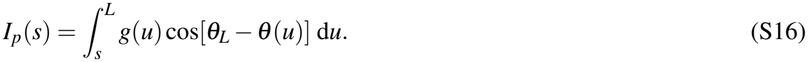

The average curvature along the rod becomes,

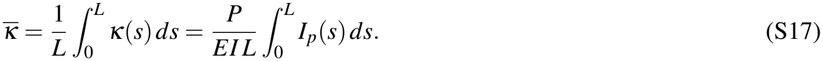

If we make the approximation cos[*θ*_*L*_ − *θ* (*u*)] ≈ 1, then *I*_*p*_(*s*) ≈ *L* − *s*, and *κ*(*s*) ≈ *P*(*L* − *s*)*/EI*. The average curvature becomes

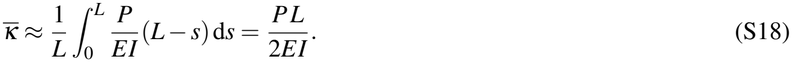

The above equation tells us the relationship between curvature of the neurite, a given force *P* acting on the tip in the normal direction, the bending rigidity, and the length of the active region *L* that is not adhered to the substrate. Therefore, the curvature of the neurite can be increased by decreasing the bending rigidity *EI*, increasing the length of the nonadherent region, or increasing the magnitude of the external force(s) in the growth cone acting on the neurite.

### Numerical methods

After the neurite grows and adheres, the mechanical model consisting of Eq. S2, Eq. S5 - Eq. S8, and boundary conditions are discretized and then solved numerically using Newton’s method to solve a system of nonlinear equations of the form ***R***(***z***) = 0.

The centerline of the neurite is initially discretized into *N* edges (*N* + 1 nodes). As the neurite grows, nodes closer to the clamped base are fixed in space so that the active region maintains *N* edges. The spacing between the nodes is fixed at Δ*s* = *L/N*, where *L* = 10 *µ*m and *N* = 40. We solve for the variables *x*_*i*_, *y*_*i*_, *Q*_*x,i*_, *Q*_*y,i*_, *θ*_*i*_, and *m*_*i*_ for *i* = 1, … *N*. We also solve for the local axial deformation *g*_*i*+1*/*2_ at each each edge for *i* = 1, …, *N* − 1.

For each discretized edge *e*_*i*+1*/*2_ joining a left node *i* and right node *i* + 1, we define the unit tangent and normal vectors by,

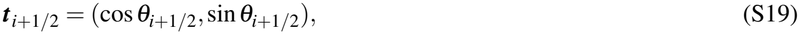

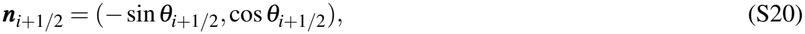

where *θ*_*i*+1*/*2_ is the average of *θ*_*i*_ and *θ*_*i*+1_. Similarly, ***Q***_*i*+1*/*2_, *Q*_*t,i*+1*/*2_, *Q*_*n,i*+1*/*2_, and *m*_*i*+1*/*2_ are averaged to obtain values at the midpoint of edge *e*_*i*+1*/*2_.

Eq. S2 is discretized by

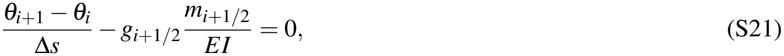

and Eq. S5-Eq. S8 are each discretized as follows:

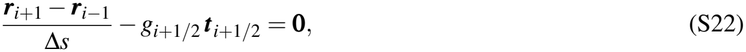

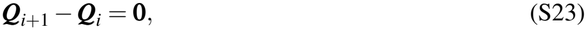

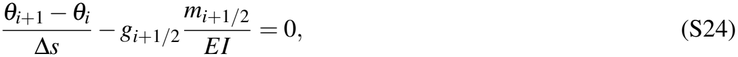

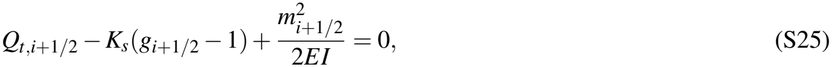

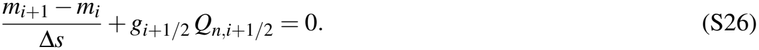

The six boundary boundary conditions are expressed discretely as

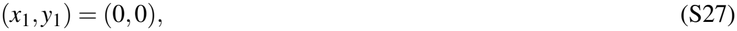

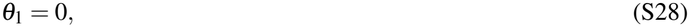

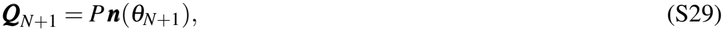

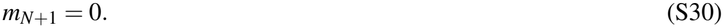

The unknowns are represented by one vector:

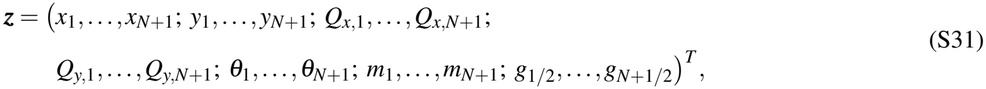

where ***r***_*i*_ = (*x*_*i*_, *y*_*i*_) ^⊤^ is the centerline position, ***Q***_*i*_ = (*Q*_*x,i*_, *Q*_*y,i*_)^⊤^ is the internal force, *θ*_*i*_ is the tangent angle, *m*_*i*_ is the internal bending moment, and *g*_*i*+1*/*2_ is the local stretch of the edge connecting ***r***_*i*_ to ***r***_*i*+1_. The system therefore contains 7*N* + 6 unknowns and the same number of residual equations.

### Curvature extraction using smoothing splines

We estimate neurite curvature from ordered centerline coordinates in experimental images. The coordinates are expressed in micrometers, with the positive *y*-direction pointing upward. For each fixed image or acquired frame, let ***r*** _*j*_ = (*x* _*j*_, *y* _*j*_), *j* = 1, …, *n*_*d*_, denote the coordinates ordered from the selected proximal end toward the distal end. We define the cumulative chord-length parameter

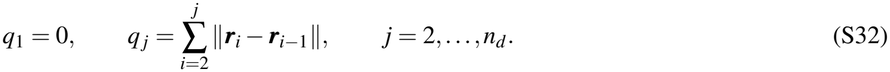

The parameter *q* measures distance along the polygon joining the data points. It is distinct from the reference material coordinate *s* and from the arclength *l* of the fitted curve. We linearly interpolate the polygon at uniformly spaced values 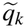, obtaining coordinates 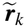, *k* = 1, …, *n*_*f*_. We then fit a parametric cubic smoothing spline ***r***_spl_ (*q*) = (*x*(*q*), *y*(*q*)) using MATLAB’s csaps function. The same smoothing parameter *p*_spl_ is used for both coordinate components. The fitting procedure minimizes

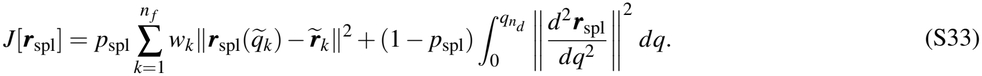

The first term measures agreement with the resampled coordinates, and the second penalizes variation in the coordinate derivatives. For fixed images, *w*_*k*_ = 1. For live-image sequences, we use trapezoidal weights on the fitting grid, normalized to have mean one. The resampled coordinates are fitting sites, not additional experimental measurements. We obtain the first and second spline derivatives using the MATLAB function fnder. Signed curvature is given by

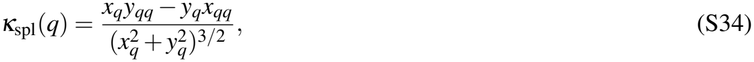

where subscripts denote differentiation with respect to *q*. The physical arclength of the fitted curve is

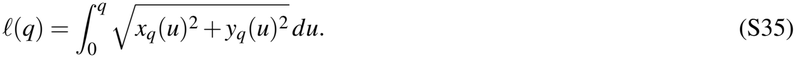

We evaluate this integral using cumulative trapezoidal quadrature on a dense parameter grid. Provided the parameter speed 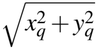 remains nonzero, the arclength map is increasing. We invert the sampled map by linear interpolation and evaluate the spline derivatives at uniformly spaced arclength locations. This gives *κ*_exp_(*l*) = *κ*_spl_(*q*(*l*)), the same geometric quantity *dθ/dl* used in the mechanical model.

#### Fixed images

Unless a fixed smoothing parameter is supplied, we select *p*_spl_ separately for each trace using a prescribed root-mean-square positional tolerance *ε*_fit_. The discrepancy is the square root of the mean squared Euclidean distance between the fitted and resampled coordinates. We adjust *p*_spl_ to match this tolerance, retaining the least-squares straight-line fit if it already satisfies the tolerance. This setting controls positional smoothing and is not a curvature uncertainty estimate. Each fixed image provides a spatial profile *κ*_exp_(*l*) without an assigned time history.

#### Live-image sequences

We apply the spatial fitting procedure separately to each acquired frame, keeping *p*_spl_ and the spatial sampling settings fixed across the sequence. Frame *j* is associated with its acquisition time *t* _*j*_ = (*j* −1)Δ*t*_image_, giving *κ*_exp_(*l, t* _*j*_). No additional spline is fitted to curvature in space or time during this extraction procedure. Endpoint and other flagged estimates are excluded after fitting. The corresponding coordinates remain in the spline fit and may influence neighboring estimates.

### Inference of the normal tip force from experimental curvature

We determine the signed normal tip force *P* by matching a model curvature observable to its experimental target. The bending rigidity and axial stiffness are prescribed. We denote the fixed reference length of the active region by *L*_*a*_, so that the upper limit *L* in Eq. S14 is *L*_*a*_. The curvature relation is

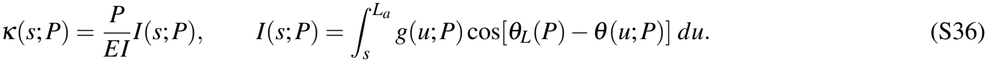

The angle and stretch fields depend on the equilibrium shape at the trial force. Consequently, *I*(*s*; *P*) is not a prescribed coefficient when only a curvature target is supplied.

The discrete moment balance evaluates the force projection at edge midpoints. With Δ*s* = *L*_*a*_*/N* and *θ*_*i*+1*/*2_ = (*θ*_*i*_ + *θ*_*i*+1_)*/*2, define *f*_*i*+1*/*2_ = *g*_*i*+1*/*2_ cos(*θ*_*N*+1_ − *θ*_*i*+1*/*2_). Then

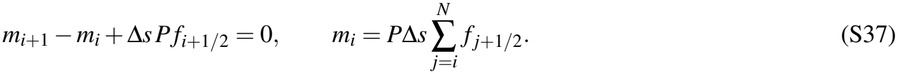

The second expression follows by summing to the zero-moment tip. Thus, the integral relation is represented by midpoint quadrature within the mechanical equations.

#### Model curvature statistic

Let *C* (***z***) denote the signed curvature statistic computed from the model’s mechanical state, not from the experimental images. This statistic is matched to the corresponding experimental curvature target *κ*_target_. The implementation supports two definitions. For the first active edge adjacent to the moving substrate-adhesion location, we use

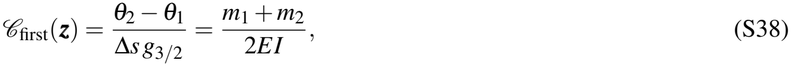

where the last equality holds at discrete equilibrium. This is an edge curvature, rather than the curvature at the distal tip.

For a mean over retained parts of the complete neurite, we combine the saved adhered edges with the current active edges. The retained windows *W* are the intervals of the experimental fitted arclength remaining after unreliable curvature estimates have been excluded. These intervals are mapped onto the model’s complete current arclength using their normalized arclength endpoints. Let Δ*l*_*e*_ and Δ*θ*_*e*_ be each edge’s current length and turning angle, and let *a*_*e*_(*W*) be the total length of overlap between the mapped windows and edge *e*. The corresponding model curvature statistic is

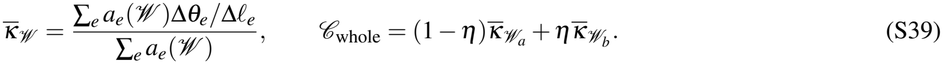

The window endpoints are supplied as fractions of the complete current arclength. The windows, coefficient *η*, previously adhered edges, and experimental target are inputs from the calling procedure. The experimental curvature statistic must correspond to the selected model curvature statistic.

#### Experimental target for live-image sequences

For frame *j*, let 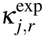 be the signed curvature at current arclength *l*_*j,r*_, and set Δ*l*_*j,r*_ = *l*_*j,r*+1_ − *l*_*j,r*_. The experimental mean is evaluated by trapezoidal quadrature:

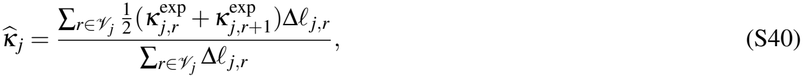

where *V*_*j*_ contains only adjacent retained sample pairs. Excluded gaps are not bridged. Between acquisition times *t*_*a*_ ≤ *t* ≤ *t*_*b*_, the target and interpolation weight are

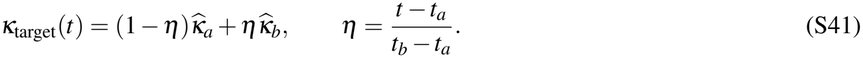

The same weight combines the model means over the retained windows of these two frames in Eq. S39. This temporal interpolation occurs after the spatial spline fits. The trapezoidal rule above averages measured curvature and it is separate from the midpoint discretization of the force integral. Fixed images supply spatial curvature without an observed time history. Assigning their targets to simulation times requires an additional growth assumption.

#### *P* calibration

For a prescribed target *κ*_target_, we first solve

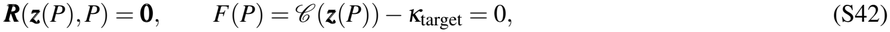

where the force *P* in this section is dimensional (in pN). The implementation uses a dimensionless computational force *P*_c_ related by

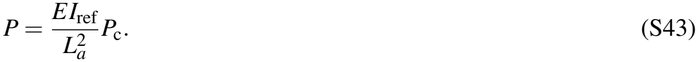

Here *EI*_ref_ is the reference bending rigidity used for nondimensionalization, as listed in Table S1. The two nonlinear solves address distinct problems. In the inner solve, the trial tip force *P* is prescribed, and the mechanical equilibrium equations ***R***(***z***, *P*) = **0** are solved for the mechanical state ***z***. In the outer solve, *P* is treated as an unknown and adjusted until the curvature computed from the equilibrium configuration matches the prescribed experimental target, i.e., *F*(*P*) = 0. Since the equilibrium state depends nonlinearly on *P*, each trial force requires a new mechanical equilibrium solve. If *P* were prescribed, only the inner solve would be required. Although the mechanical equations and the curvature constraint could be solved simultaneously as a coupled nonlinear system, the nested formulation allows the existing mechanical solver to be retained within a scalar force-identification procedure. At a given growth step, the previously adhered centerline edges and the current substrate-adhesion (clamp) location and orientation are prescribed. These, along with the reference active length and mesh, are held fixed during the force search. Growth and adhesion are not advanced between trial forces. The local axial stretch *g* remains an unknown, so the current arclength of the active region may differ slightly from its fixed reference length.

At a fixed trial *P*, we solve the mechanical equations using a damped Newton method with an analytical Jacobian:

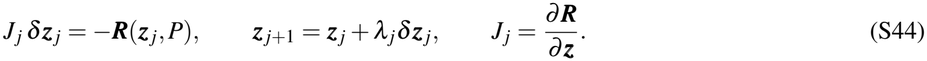

The step length is first limited to keep every edge stretch above a positive threshold *g*_min_. It is then halved until

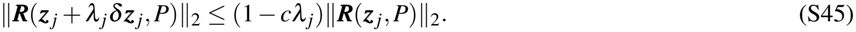

Here *c >* 0 specifies the required residual decrease. Nearby converged states provide initial guesses. If a direct trial is unsuitable or fails, adaptive load continuation proceeds from the unloaded straight state.

For the outer force equation, we first test the unloaded state. If it satisfies the target, we accept *P* = 0. Otherwise, a linearization of the selected observable at the unloaded state and the previous force initialize the search. We expand a force interval within prescribed signed bounds until *F* changes sign. Within this bracket we attempt the scalar Newton update

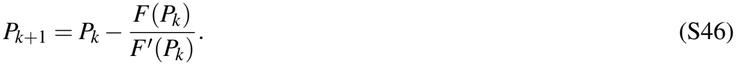

An inadmissible Newton proposal is replaced by a bracket secant proposal. If the proposal is nonfinite or too close to either bracket endpoint, we use bisection. After an unconverged trial, we update the bracket using the sign of its curvature mismatch.

The force sensitivity is obtained by differentiating the equilibrium equations:

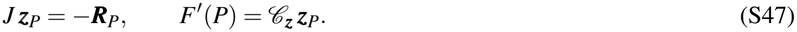

For the first-edge observable, its derivative is evaluated analytically. For the retained-region mean, the mechanical sensitivity is still obtained from this linear system, while the directional derivative of the observable is approximated by a centered difference along ***z***_*P*_.

We accept a force only when both stopping conditions hold:

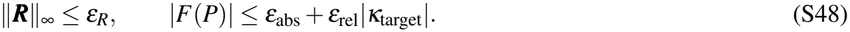

The mechanical tolerance is applied to the scaled residual used by the implementation. The numerical tolerances and other computational parameters are listed in Table S1. This procedure is a root solve for equilibrium and curvature matching. Residual reduction in the Newton line search is used to obtain convergence. No separate least-squares minimization is performed. Failure to obtain a converged bracketed solution is reported for the searched force range and equilibrium branch.

**Table S1:**
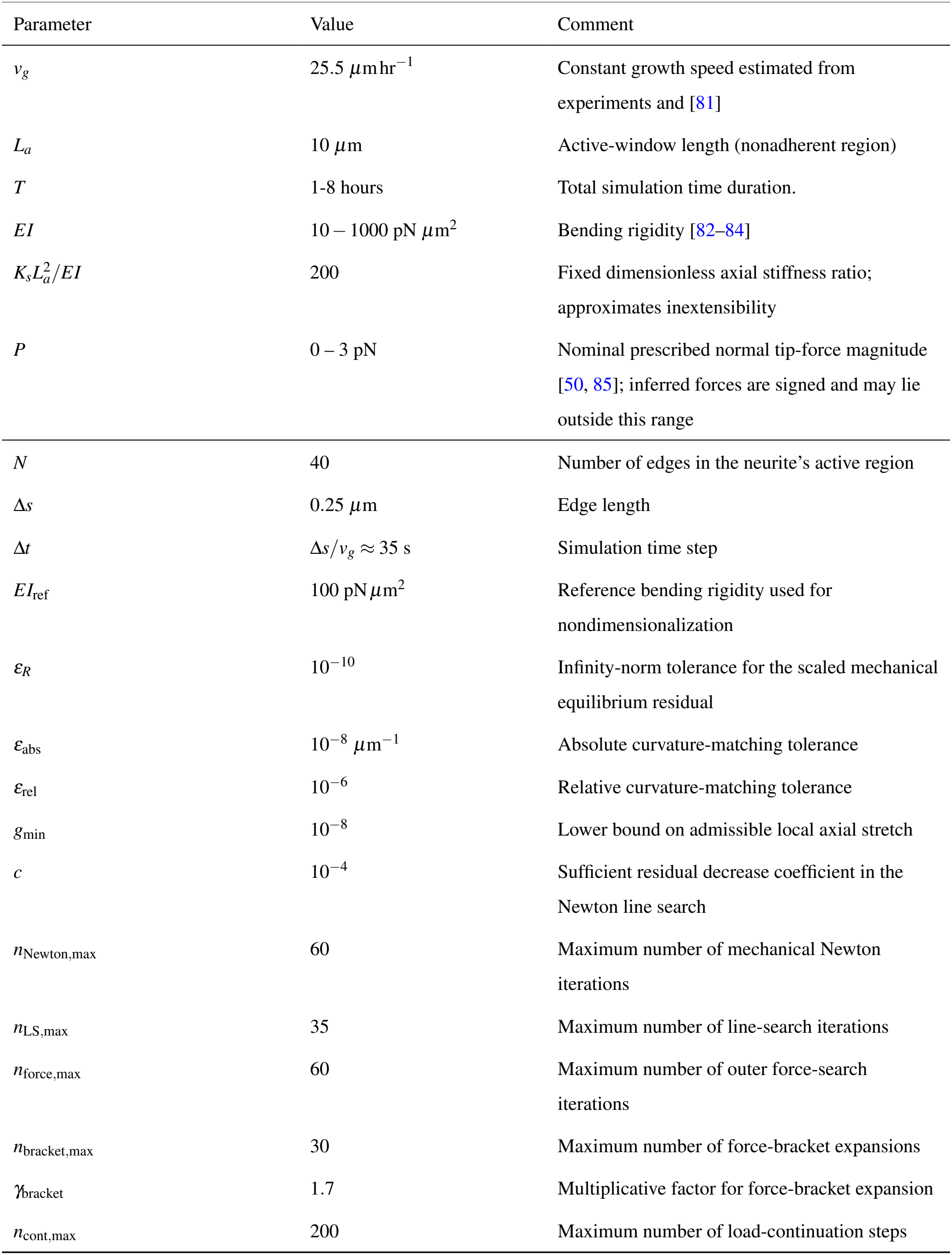
Model Parameters and Numerical constants.

## Supplemental Figures

**Figure S1.**
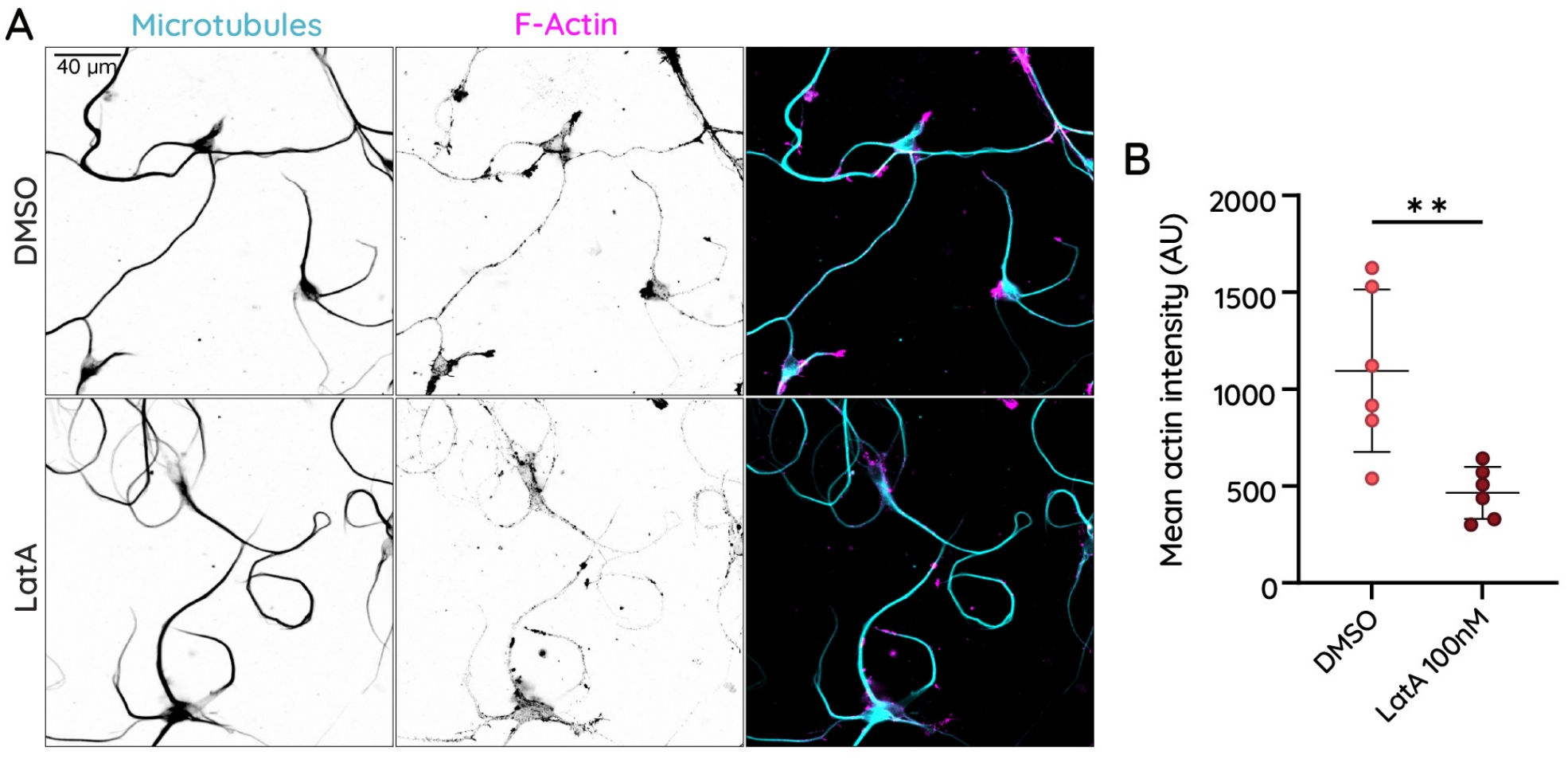
Treatment of primary neurons with 100 nM LatA causes a reduction in neuronal F-actin. **A)** Representative images of microtubules (first column, cyan) and F-actin (second column, magenta) in both DMSO (top row) and LatA-treated (bottom row) neurons. **B)** Quantification of mean actin intensity within neurites of DMSO and LatA-treated neurons. Manual neurite tracing was used as ROIs to determine mean actin intensity. Data was collected from the following n fields of view from two independent experiments: DMSO, n=6; LatA, n=6. Each dot represents a single field of view. Error bars indicate mean ± SD. Unpaired t-test was used to determine significance with ** = *p* ≤ 0.01.

**Figure S2.**
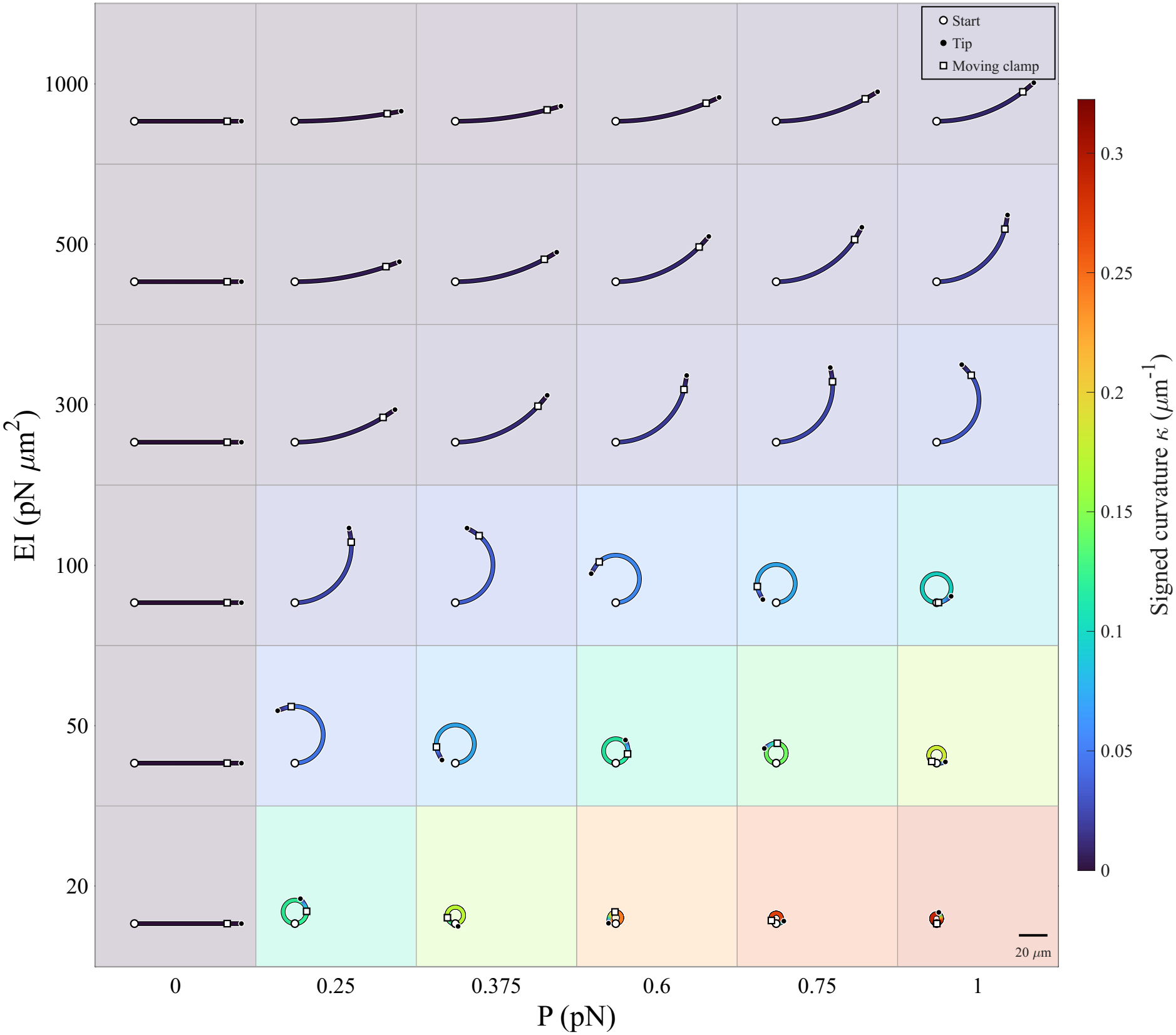
The ratio between bending rigidity (*EI*) and normal tip force (*P*) governs neurite curvature and looping morphology. Final neurite centerlines from Grow-Adhere-Bend simulations for six values of bending rigidity (*EI* = 20, 50, 100, 300, 500, and 1000 pN *µ*m^2^) and six constant normal tip forces (*P* = 0, 0.25, 0.375, 0.6, 0.75, and 1 pN). All simulations used an active-region length of 10 *µ*m, a growth speed of 25.5 *µ*mhr^−1^, and a final reference length of 75 *µ*m. The color along each centerline indicates the local signed curvature, while the background color of each cell represents the length-weighted mean signed curvature of the entire neurite, using a lighter version of the same color scale. Open circles indicate the starting point, filled circles indicate the distal tip, and open squares indicate the moving clamp. Increasing *P* or decreasing *EI* produces greater curvature, with tighter loops forming at higher force-to-rigidity ratios. Scale bar, 20 *µ*m.

**Figure S3.**
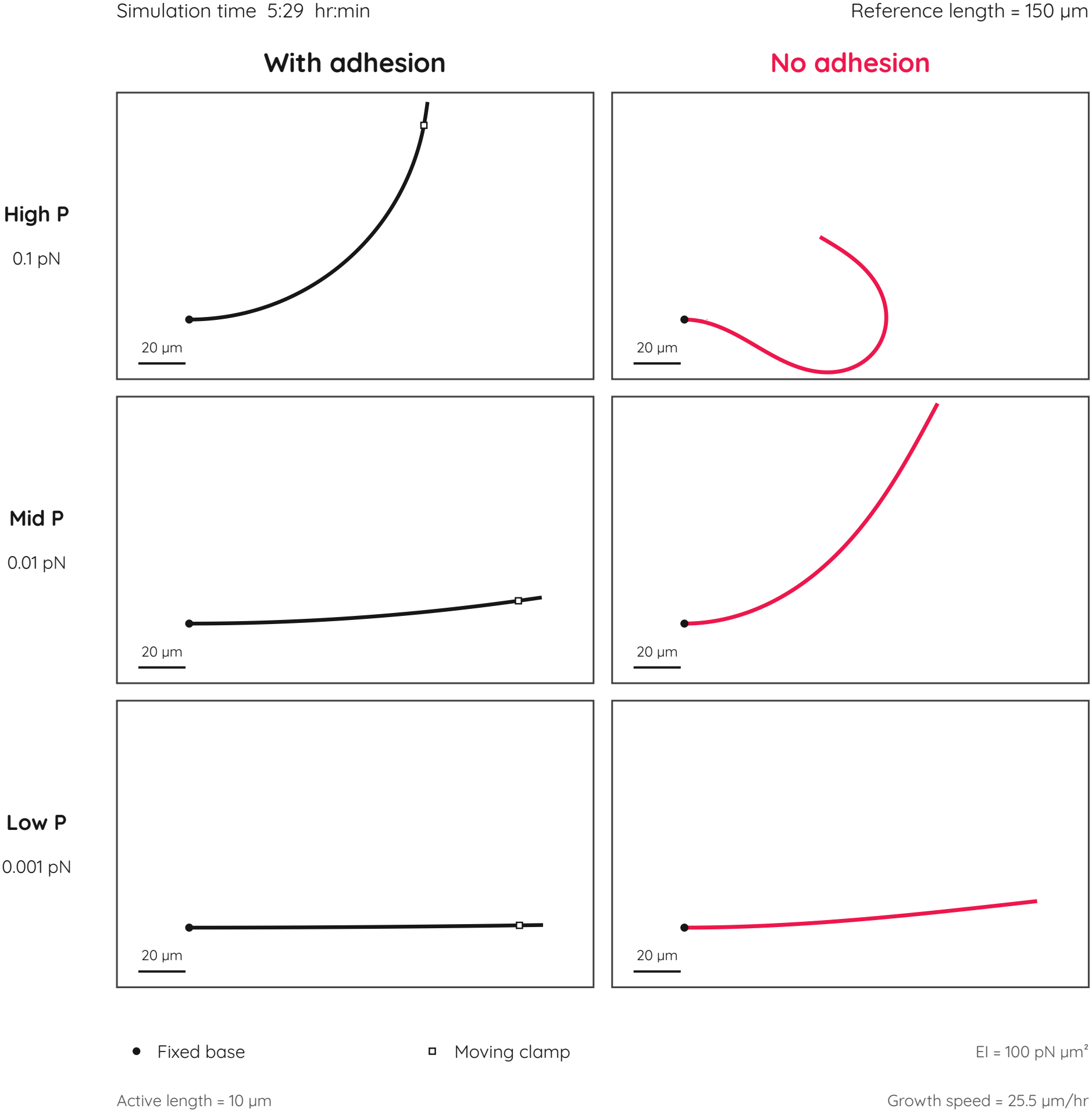
Substrate adhesion alters neurite morphology in response to normal tip forces. Final simulated neurite centerlines with substrate adhesion (left column, black) and without substrate adhesion (right column, magenta) for constant normal tip forces of *P* = 0.1, 0.01, and 0.001 pN (top to bottom). All simulations used a bending rigidity of *EI* = 100 pN *µ*m^2^ and a growth speed of 25.5 *µ*mh^−1^, starting from a reference length of 10 *µ*m and growing to 150 *µ*m over approximately 5.49 hr. With adhesion, the proximal shaft remains fixed to the substrate and bending is restricted to a distal active region of length 10 *µ*m. Without adhesion, the entire growing neurite can deform about its fixed base. Filled circles indicate the fixed base, and open squares indicate the moving clamp. Comparison across force levels illustrates how substrate adhesion restricts mechanical deformation of the shaft and alters the resulting outgrowth trajectory. Scale bars, 20 *µ*m.

**Figure S4.**
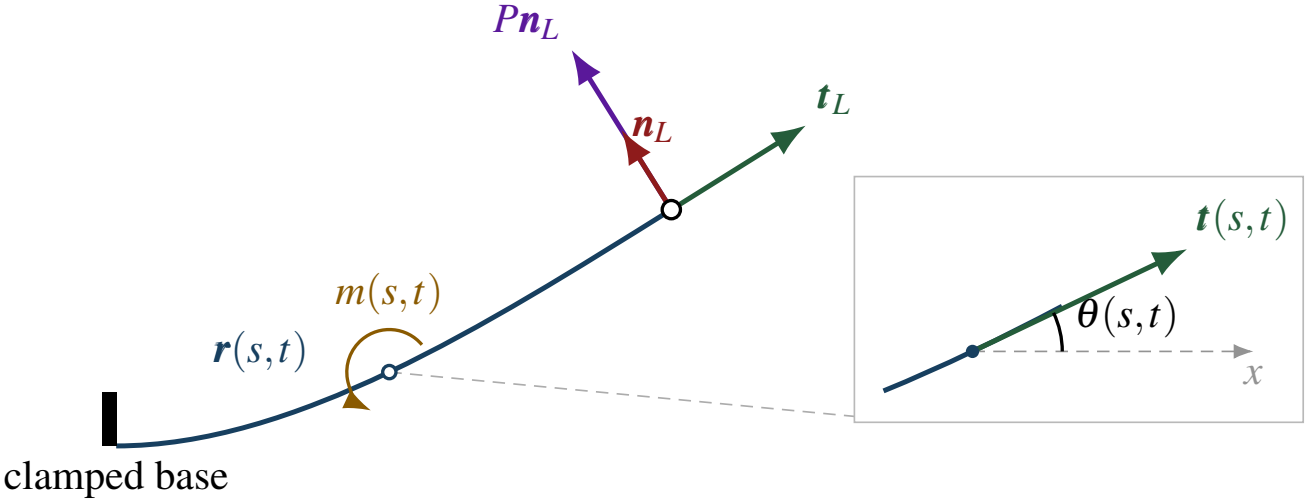
Schematic of the planar mechanical model. The neurite centerline *r*(*s, t*) is clamped at *s* = 0. At the distal endpoint, *s* = *L*, a normal follower force *Pn*_*L*_ is applied, where *t*_*L*_ and *n*_*L*_ denote the local unit tangent and normal, respectively. The scalar internal bending moment *m*(*s, t*) is illustrated at a representative interior point. No external endpoint moment is applied, so *m*(*L, t*) = 0. The inset illustrates the local tangent angle *θ* (*s, t*) measured relative to the positive horizontal axis.

## Supplemental Movies

**Movie M1: Neurite looping occurs during active outgrowth** Timelapse images of DIV2 neurons visualizing microtubules (SPY650-Tubulin, grayscale) and actin (SPY555-FastAct_X, red). Images were acquired 10 hr before and for 14 hr after treatment with 100 nM LatA and imaged every 20 min throughout the duration of the acquisition.

**Movie M2: LatA-induced looping has no bias in rotational direction**. Timelapse images of a neurite at DIV3 visualizing microtubules (SPY650-Tubulin, grayscale) and actin (SPY555-FastAct_X, red) upon treatment with LatA in the first frame, followed by looping events generated off the same neurite in both counter-clockwise and clockwise directions. Images were acquired at the start of 100 nM LatA treatment and every 15 min for 25 hr.

**Movie M3: Growth cone of neuron treated with DMSO-control**. Timelapse images of a neurite’s distal end at DIV4 visualizing microtubules (SPY650-Tubulin, grayscale) and actin (SPY555-FastAct_X, red) upon treatment with DMSO. Images were acquired every 15 min over the span of 225 min.

**Movie M4: Growth cone of a neuron treated with LatA undergoing a looping event**. Timelapse images of a neurite at DIV2 visualizing microtubules (SPY650-Tubulin, grayscale) and actin (SPY555-FastAct_X, red) upon treatment with 100 nM LatA and undergoing a looping event. Images were acquired every 30 sec over the span of 60 min.

**Movie M5: Transition zone actin sterically impedes microtubule advance in DMSO but not LatA treated neurons**. Timelapse images of a neurite at DIV2 visualizing microtubules (SPY650-Tubulin, grayscale) and actin (SPY555-FastAct_X, red) upon treatment with DMSO or 100 nM LatA. Images were acquired every 10 sec over the span of 10 min.

**Movie M6: Dynamic model matches live-cell loooping event** Side-by-side comparison of the live-cell looping event shown in Movie M4 and the corresponding Grow-Adhesion-Bend model simulation with a bending rigidity of *EI* = 100 pN *µ*m^2^. Time-lapse images of a DIV2 neurite treated with 100 nM LatA visualize microtubules (SPY650-Tubulin, grayscale) and F-actin (SPY555-FastAct_X, red). The simulated neurite (solid black line) is overlaid with the experimentally extracted centerline (dashed gray line). The normal tip force *P*, inferred from experimental curvature, is displayed throughout the simulation. Images were acquired every 30 sec over approximately 60 min, with the acquisition sequence condensed into an 8-sec movie.

**Movie M7: Grow-Adhere-Bend Model** Simulations of neurite outgrowth with (black) and without (magenta) substrate adhesion over a period of 4 hr, with a bending rigidity of *EI* = 100 pN *µ*m^2^. The target curvature was obtained using the spline-based curvature extraction and interpolation procedure applied to the newly grown, bending portion of the neurite identified by comparing the first two images in Fig. 3B (0 and 11.75 hr relative to LatA treatment). In the adhesion model, bending is restricted to the distal active region, while the remainder of the neurite is fixed to the substrate. In the absence of adhesion, the entire growing neurite is free to bend about its fixed base. The filled circle and open square indicate the fixed base and moving clamp, respectively.

## Notes

### Competing Interest Statement

The authors have declared no competing interest.

